# Nonlipogenic ABCA1 inducers (NLAI): screening for correctors of unwanted lipogenesis

**DOI:** 10.64898/2026.12.15.774366

**Authors:** Fahmida Alam, Martha Ackerman-Berrier, Anandhan Annadurai, Katelyn Nicole-Clarke, Candace Outten, Ganga Reddy Velma, Christopher Penton, Soumya Reddy Musku, Megan S. Laham, Manan Rana, Nina Ma, Senthilkumar Thulasingam, Gregory R. J. Thatcher

## Abstract

Pharmacological induction of ATP-binding cassette transporter A1 (ABCA1) through liver X receptor (LXR) activation offers therapeutic potential for Alzheimer’s disease and related dementias (ADRD), but clinical development of LXR agonists has been hindered by unwanted hepatic lipogenesis. Here, we investigated a complementary strategy toward achieving nonlipogenic ABCA1 induction by combining LXR agonists with small molecule “correctors” of unwanted lipogenic signaling. Comparative profiling of six structurally diverse LXR agonists revealed varying degrees of separation between ABCA1 induction and hepatic lipogenic transcription. Farnesoid X receptor (FXR) agonists produced gene-dependent corrective effects but failed to achieve coordinated suppression of lipogenic gene expression. To explore alternative pharmacological mechanisms, a high-throughput screening platform was developed integrating a HepG2 sterol regulatory element (SRE)-luciferase assay, cytotoxicity assessment, and a CCF-STTG1 ABCA1-luciferase counterscreen. Screening of 2,082 library entries, comprising 1,729 FDA-approved drugs and 353 natural products, identified four candidate correctors: avacopan, lenvatinib, tezacaftor, and 17-AAG. These compounds preferentially suppressed SRE-dependent transcription within defined concentration ranges and attenuated multiple LXR agonist-induced lipogenic transcripts, including SREBF1, FASN, and SCD1. Avacopan exhibited the clearest preservation of ABCA1 reporter activity, while protein-level characterization provided additional evidence of corrective activity for both avacopan and 17-AAG. LXR coregulator recruitment assays revealed no substantial reversal of agonist-induced coregulator responses by these two compounds, suggesting alternative mechanisms of correction. Collectively, these findings provide in vitro proof of concept for a corrector-based combination strategy and establish a functional screening framework for developing nonlipogenic ABCA1-inducing therapies.

## Introduction

Enhancing cholesterol transport while avoiding adverse hepatic lipid responses is a central challenge in developing therapies that regulate lipid metabolism. This challenge is particularly relevant to Alzheimer’s disease (AD) and related dementias (ADRD). The apolipoprotein E (APOE) ε4 allele is a major genetic risk factor for late-onset AD.^1^ Studies in human induced pluripotent stem cell-derived glia further associate APOE4 with altered lipid metabolism and intracellular lipid droplet accumulation.^2^ These findings support investigating approaches that improve cellular lipid handling as a complement to strategies targeting amyloid-β (Aβ) and tau pathology. Pharmacological induction of ATP-binding cassette transporter A1 (ABCA1) offers one approach to enhancing cholesterol transport, apolipoprotein lipidation, and Aβ clearance.

ABCA1 transfers cellular cholesterol and lipids to lipid-poor apolipoproteins. In the central nervous system (CNS), ABCA1 supports the formation of APOE-containing lipoprotein particles. ABCA1-deficient mice exhibit reduced brain and cerebrospinal fluid APOE levels and impaired lipidation of astrocyte-secreted APOE,^3^ whereas ABCA1 overexpression enhances APOE lipidation and reduces amyloid deposition in the PDAPP mouse model of AD.^4^ In peripheral tissues, ABCA1-mediated lipid transfer to apolipoprotein A-I initiates nascent high-density lipoprotein (HDL) formation and contributes to reverse cholesterol transport.^5, 6^ These functions provide a rationale for developing ABCA1 inducers for neurodegenerative and metabolic disorders, although therapeutic benefit in patients remains to be established.

Liver X receptors (LXRs) regulate ABCA1 transcription and provide a pharmacological route to enhancing cholesterol transport.^5, 6^ LXRα (NR1H3) is highly expressed in metabolically active tissues, including the liver, whereas LXRβ (NR1H2) has a broad tissue distribution.^7, 8^ Both isoforms form heterodimers with retinoid X receptor (RXR) and regulate transcription through LXR response elements.⁵ Ligand-dependent activation involves coactivator recruitment and/or corepressor displacement (**Figure 1A**).^9^ Synthetic LXR agonists increase cholesterol transport-related responses and reduce atherosclerotic lesion development in experimental models.^10^ However, LXR activation also engages hepatic SREBP1c-dependent lipogenic pathways.^7, 8^ The association of desired ABCA1 induction with unwanted hepatic lipogenesis has therefore motivated the development of nonlipogenic ABCA1 inducers (NLAIs; **Figure 1B**).

**Figure 1:**
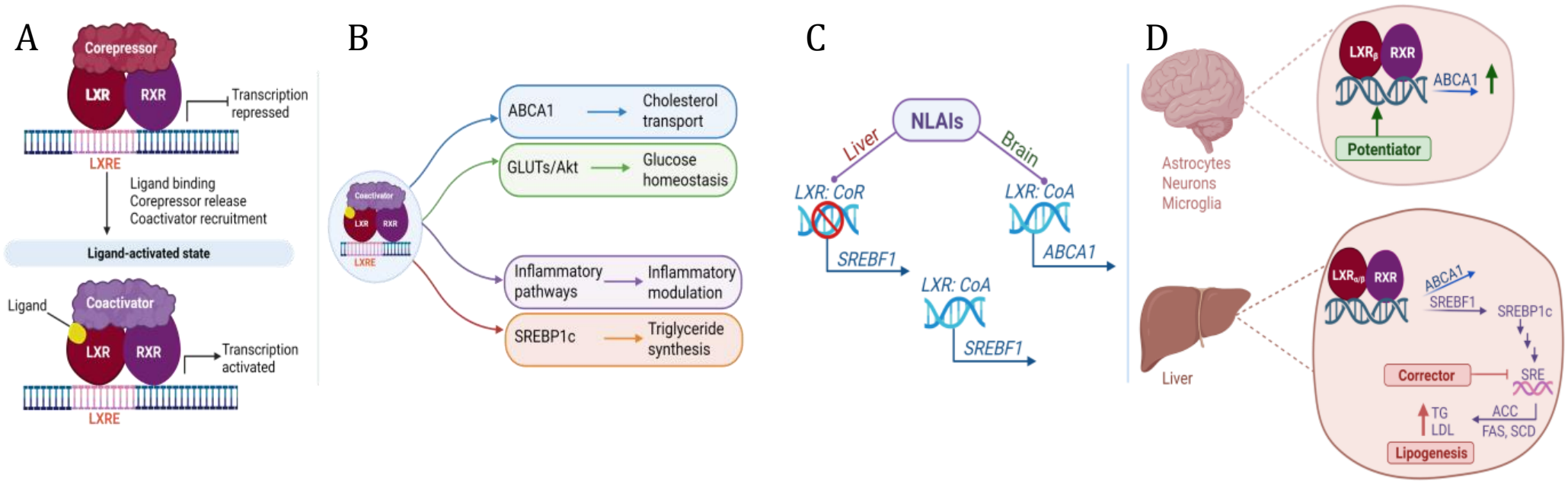
LXR signaling and the rationale for targeting downstream lipogenesis with correctors. LXR transcriptional complexes are RXR heterodimers that can be activated by a canonical mechanism of coregulator recruitment or an alternative de-repression mechanism of (A). a constitutively repressed complex by corepressor displacement. (B). ABCA1 gene transcription leads to cholesterol efflux and mobilization, APOE lipidation and potentially Aβ clearance, in addition to other mechanisms of potential benefit in ADRD; whereas SREBF1 transcription initiates a lipogenic program in the liver leading to unwanted LDL formation and TG elevation. (C), and (D). Proposed approaches to correct the lipogenic effects of LXR agonists in liver: a liver-sparing LXRβ agonist, differential corepressor stabilization, DMPK-driven design, and an LXRβ agonist plus a corrector (an LXR antagonist/inverse agonist, a non-LXR nuclear receptor ligand, or a non-nuclear-receptor compound).

The prominent hepatic expression of LXRα has encouraged the design of LXRβ-selective agonists intended to retain cholesterol transport activity while reducing lipogenesis.^11^ Clinical experience nevertheless illustrates the limitations of relying on isoform selectivity alone. The LXRβ-selective agonist BMS-852927/XL041 activated reverse cholesterol transport pathways in humans but also increased plasma and hepatic triglycerides (TG) and low-density lipoprotein cholesterol (LDL-C), and reduced circulating neutrophils, despite favorable preclinical profiles in mice and cynomolgus monkeys.^12^ These findings demonstrate that receptor selectivity and an acceptable lipid profile in animals do not necessarily predict an adequate therapeutic window in humans.

Our laboratory has pursued NLAI discovery through phenotypic screening and medicinal chemistry. The lead compound CL3-3 increased ABCA1 expression and APOE lipidation and improved AD-associated phenotypes in mice expressing human APOE3/APOE4 without increasing TG under the conditions examined.^13^ Subsequent cellular profiling showed that favorable animal responses can coexist with lipogenic transcriptional activity in hepatocarcinoma cells.^14^ This discrepancy supports evaluating LXR ligands across complementary assays rather than inferring nonlipogenic activity from receptor selectivity or a single experimental model. In the present study, GW3965, T0901317 (T0), XL041, Merck compound 9 (MK9), and CL3-3 provide a comparative panel for examining the relationship between ABCA1 induction and hepatic lipogenic responses in vitro.

Ligand-dependent coregulator interactions offer another route toward functional separation of LXR responses. Different coregulator requirements at the ABCA1 and SREBF1 promoters suggest opportunities to preserve cholesterol transport-related transcription while maintaining repression of lipogenic pathways.^9^ Structural studies associate distinct ligand-induced receptor conformations with differences in cholesterol transport and lipogenic activity,^15^ and precision coregulator time-resolved Förster resonance energy transfer (pCRT) profiling reveals diverse coactivator recruitment and corepressor interaction signatures among LXR ligands.^14^ Strategies toward NLAI therefore include liver-sparing LXRβ-selective agonists,^12^ LXRβ-selective ligands that favor differential hepatic corepressor stabilization,^14^ and drug metabolism and pharmacokinetics (DMPK)-guided approaches that exploit differences in exposure or disposition.^15^ These strategies may overlap and contribute jointly to the separation of desired and unwanted responses (**Figure 1C**).

Here, we investigate a complementary approach: combining an ABCA1-inducing LXR agonist with a second compound that attenuates its unwanted hepatic effects (**Figure 1D**). We define this second agent, termed a “corrector,” functionally by its ability to reduce agonist-induced lipogenic responses while preserving the desired ABCA1 response under the conditions evaluated. The proposed therapeutic combination pairs an LXRβ-selective agonist with a corrector, while established LXR agonists provide experimental tools for assessing corrective activity. This approach allows the ABCA1-inducing and anti-lipogenic components of a combination to be evaluated and optimized separately.

Candidate correctors may act through nuclear receptors other than LXR or through targets outside the nuclear receptor family. Direct LXR inhibition provides a useful pharmacological comparison: the liver-selective inverse agonist SR9238 reduced hepatic lipogenesis and lipid accumulation in mice,^16^ but preservation of agonist-induced ABCA1 activity must be assessed when considering such compounds for combination treatment. Among non-LXR nuclear receptor ligands, farnesoid X receptor (FXR) agonists provide a rationale for correcting lipogenic responses through suppression of SREBP1c via the small heterodimer partner (SHP) pathway.^17^ Compounds with established non-nuclear-receptor targets expand the scope of discovery beyond these receptor-directed approaches. In each case, reduced lipogenic signaling must be distinguished from cytotoxicity, reporter interference, and inhibition of the desired ABCA1 response.

The objective of this study is to evaluate the corrector strategy through comparative LXR agonist profiling, testing of nuclear receptor-directed candidates, and phenotypic high-throughput screening of drug and bioactive compound collections. HepG2 sterol regulatory element (SRE)-luciferase assay is used to identify inhibitors of lipogenesis-associated transcription, with LXR agonist co-treatment experiments assessing corrective activity. CCF-STTG1 ABCA1-luciferase counterscreen evaluates the effects of candidate compounds on the desired transcriptional response. Concentration–response testing, cell viability assessment, endogenous gene expression analysis, protein-level characterization, and LXR coregulator TR-FRET profiling provide complementary evaluation of prioritized compounds. Together, these experiments test whether pharmacological combinations can separate LXR agonist-induced ABCA1 responses from unwanted hepatic lipogenic signaling and provide a framework for advancing the NLAI objective.

## Results and Discussion

### 1. Comparative LXR agonist profiling establishes the rationale for a corrector strategy

The objective of NLAI discovery is to retain ABCA1-inducing activity while avoiding unwanted hepatic lipogenic responses. As background for evaluating a corrector-based combination strategy, we compared GW3965, T0901317 (T0), XL041, Merck compound 9 (MK9), CL3-3, and AZ876. These ligands span different structures and reported pharmacological profiles (**Scheme 1**), allowing comparison of ABCA1 induction with hepatic SRE-dependent transcription and endogenous gene expression.

**Scheme 1:**
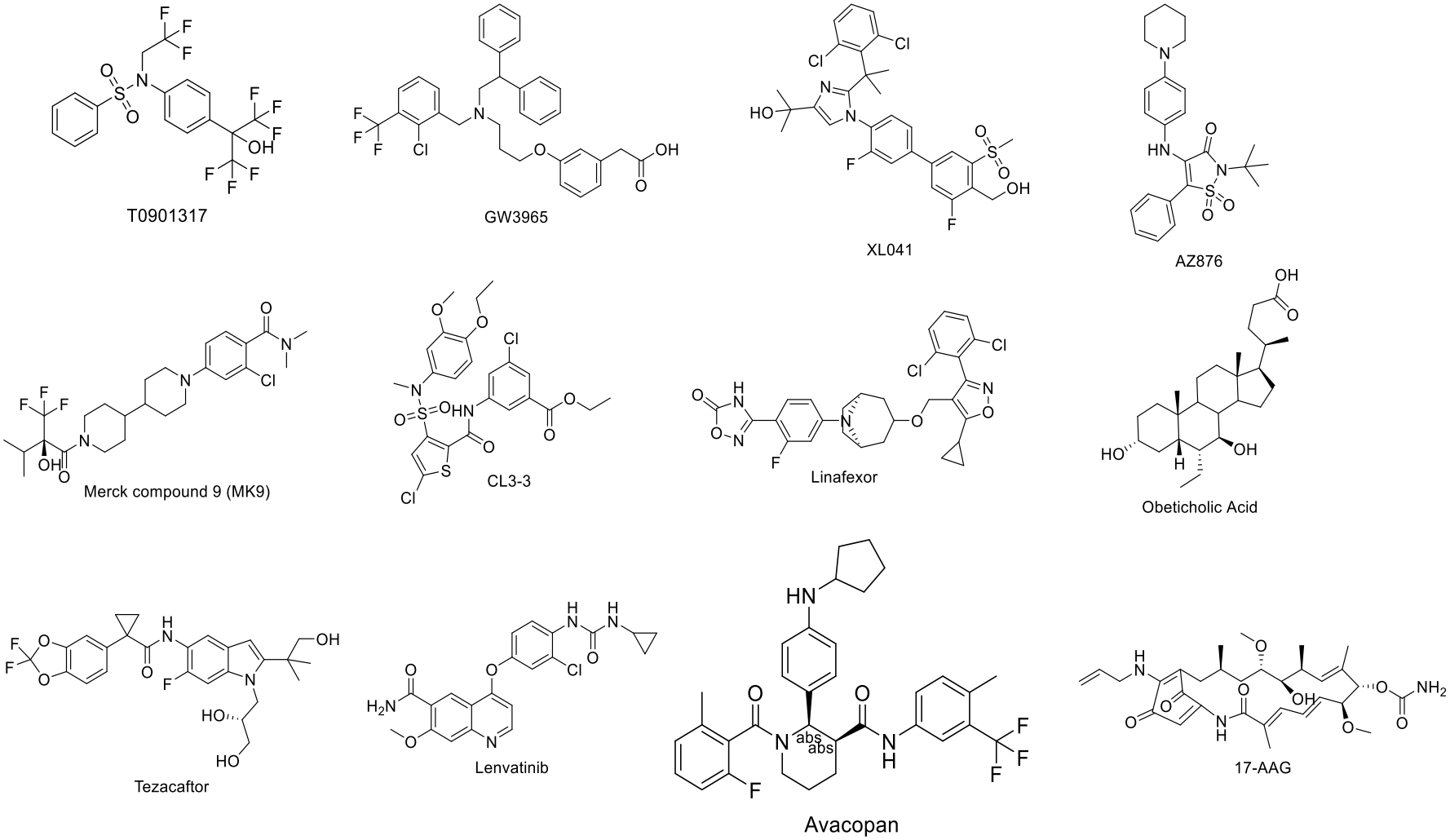
Chemical structures and corresponding compound codes of LXR and non-LXR ligands.

Much of the pharmacological understanding of synthetic LXR activation has emerged from studies using T0901317 (T0), a prototypical LXR agonist introduced in 2000.^8^ Although T0 activates both LXRα and LXRβ without significant isoform selectivity, its pharmacological activity is not restricted to LXRs. Cross-reactivity of LXR agonists with other nuclear receptors has been reported,^18^ and T0 has been described as an agonist of the farnesoid X receptor (FXR) and pregnane X receptor (PXR).^19–21^ However, coregulator recruitment TR-FRET (CRT) studies reported by Laham et al. (2026) demonstrated potent PXR agonism without detectable FXR binding. This PXR activity may complicate the interpretation of T0-mediated responses in cellular systems. Nevertheless, its lack of selectivity between LXR isoforms makes it a useful reference for normalizing receptor activation data. T0 has been widely investigated as an LXR chemical probe in preclinical disease models, including Alzheimer’s disease (AD).^22–25^

GW3965, initially reported in 2002, is another extensively studied, orally bioavailable synthetic LXR agonist that has been used in numerous preclinical investigations.^26, 27^ Although early studies suggested potential PXR agonist activity, subsequent CRT analysis did not detect PXR binding. Comparative studies of T0 and GW3965 in C57BL/6 mice following three days of treatment demonstrated substantial differences in their hepatic lipogenic effects.^27^ While T0 increased liver weight and hepatic TG levels, GW3965 did not alter these parameters even at doses of 100 mg/kg/day. T0 also strongly induced hepatic SREBP1c expression and increased fatty acid synthase (FAS) expression by approximately 38-fold, whereas in this study, GW3965 produced only minimal increases in these lipogenic markers. In contrast, GW3965 effectively stimulated ABCA1 expression, producing approximately eightfold induction in the small intestine and sevenfold induction in peripheral macrophages. More recently, the therapeutic relevance of GW3965-mediated ABCA1 induction was implied in a tauopathy mouse model associated with AD, in which the beneficial effects of low-dose GW3965 treatment were reproduced through genetic upregulation of ABCA1.^28^

XL041 (BMS-852927), a biphenyl sulfone-based LXR agonist, has also been investigated for its ability to enhance ABCA1 expression while maintaining a favorable metabolic profile. In contrast to LXR-623, clinical studies of XL041 evaluated both ABCA1 activation and the induction of lipogenic genes.^12, 29^ Preclinical investigations demonstrated favorable pharmacokinetic properties, safety, and lipid profiles in mice and cynomolgus monkeys.^12^ However, these findings did not fully translate to humans. Following multiple days of treatment, clinical studies revealed increases in plasma and hepatic lipid levels, together with neutropenia, in healthy individuals and statin-treated subjects.^11, 12^ Notably, concomitant statin administration only partially attenuated the lipid elevations. Although increased TG and low-density lipoprotein (LDL) levels and reduced neutrophil counts were observed, these peripheral adverse effects were reversible, and no serious adverse events were reported. These observations highlight the limitations of preclinical models in predicting the adverse metabolic effects of LXR agonists in humans.

Merck compound 9 (MK9) represents another LXR agonist investigated for its potential therapeutic effects in AD, although published information from Merck’s LXR research program remains limited. In 12-month-old Tg2576 familial AD (FAD) mice, subcutaneous administration of MK9 at 50 mg/kg/day for three weeks significantly increased brain ABCA1 and apolipoprotein E (apoE) protein levels without significantly altering plasma or hepatic TG concentrations, in contrast to T0 treatment.^30^ In a separate study involving monkeys treated orally with MK9 at 20 mg/kg once daily for two weeks, cerebrospinal fluid (CSF) levels of APOE and amyloid-β (Aβ) increased approximately threefold.

These changes occurred without detectable alterations in liver fat content relative to controls, unlike the responses observed with T0. These findings suggest that MK9 can enhance pathways associated with cholesterol transport and AD-related lipid metabolism; although, human data on hepatic lipid accumulation is unavailable.

AZ876 has been investigated for its effects on lipid metabolism and cardiovascular disease and was classified as lipogenic in mice by Belorusova et al.^15^ In atherosclerosis studies, AZ876 produced dose-dependent elevations in plasma TG levels while simultaneously reducing atherosclerotic lesion area by approximately 91%.^31^ These results demonstrate that substantial antiatherogenic effects can occur alongside undesirable changes in circulating lipid levels. Interestingly, low-dose AZ876 treatment also reversed cardiac hypertrophy in mice without increasing plasma TG concentrations.^32^ These findings indicate that the beneficial and lipogenic effects of AZ876 in mice are influenced by the treatment conditions, particularly the administered dose.

CL3-3 was developed through a phenotypic screening and optimization strategy aimed at identifying LXR agonists capable of inducing ABCA1 while minimizing lipogenic activity. The initial compound, CL2-57, was identified through cell-based screening using an ABCA1-luciferase reporter assay in astrocytoma cells, followed by counterscreening with an SREBP1c-luciferase reporter assay in HepG2 cells.^33^ In an obesogenic high-fat diet (HFD) mouse model, CL2-57 improved type 2 diabetes (T2D)-associated metabolic parameters, attenuated diet-induced increases in plasma and hepatic TG levels, and ameliorated additional HFD-associated metabolomic alterations.^34^ Subsequent optimization guided by phenotypic screening yielded CL3-3, a more potent LXR agonist and ABCA1 inducer. CL3-3 was evaluated in E3/4FAD mice expressing one copy each of the human APOE ε3 and ε4 alleles, resembling the APOE genotype of a substantial proportion of AD patients. These mice also express five mutant human amyloid precursor protein (APP) and presenilin 1 (PSEN1) transgenes associated with familial AD. Treatment with CL3-3 increased ABCA1 expression, enhanced APOE lipidation, and reversed multiple AD-associated phenotypes without increasing TG levels. This study provided the first demonstration of these effects in a human APOE-expressing model exhibiting hallmark Aβ pathology.^14^

Collectively, these findings highlight the therapeutic potential of LXR agonists in promoting ABCA1 expression and cholesterol transport, while also revealing considerable variability in their lipogenic effects across different experimental models. Although GW3965, MK9, and CL3-3 have demonstrated favorable lipid profiles under certain conditions, the adverse lipogenic responses associated with T0901317, XL041, and AZ876 underscore the challenge of achieving beneficial LXR activation without concomitant stimulation of hepatic lipogenesis. Furthermore, the ligand-dependent differences in LXR coregulator recruitment reported by Laham et al. (2026)^14^ suggest that structurally and pharmacologically distinct agonists may produce differential transcriptional responses. To investigate whether these differences translate into distinct ABCA1-inducing and lipogenic activities, we systematically evaluated the selected LXR agonists using complementary ABCA1-luciferase reporter assays in CCF cells and SRE-luciferase reporter assays in HepG2 cells, followed by quantitative real-time PCR analysis of endogenous lipogenic gene expression in HepG2 cells. This comparative assessment aimed to determine the extent to which beneficial ABCA1 induction could be distinguished from undesirable lipogenic transcriptional responses, thereby establishing a rationale for developing an alternative corrector-based strategy to suppress LXR agonist-associated lipogenesis while preserving ABCA1 induction.

### 2. ABCA1 induction is accompanied by compound-dependent hepatic lipogenic transcription

The agonists were first evaluated in CCF-STTG1 cells carrying an ABCA1-promoter luciferase reporter, a model used to assess ABCA1 transcriptional induction in an astrocytoma-derived cellular context.^33^ All six compounds increased ABCA1 reporter activity, with differences in potency and maximal response (**Figure 2A**). T0, GW3965, and AZ876 were active in the low-nanomolar range, whereas CL3-3 had a right-shifted concentration–response curve. XL041 and MK9 produced lower maximal responses than the reference full agonists. The fitted reporter EC50 estimates are summarized in **Table 1**.

**Figure 2:**
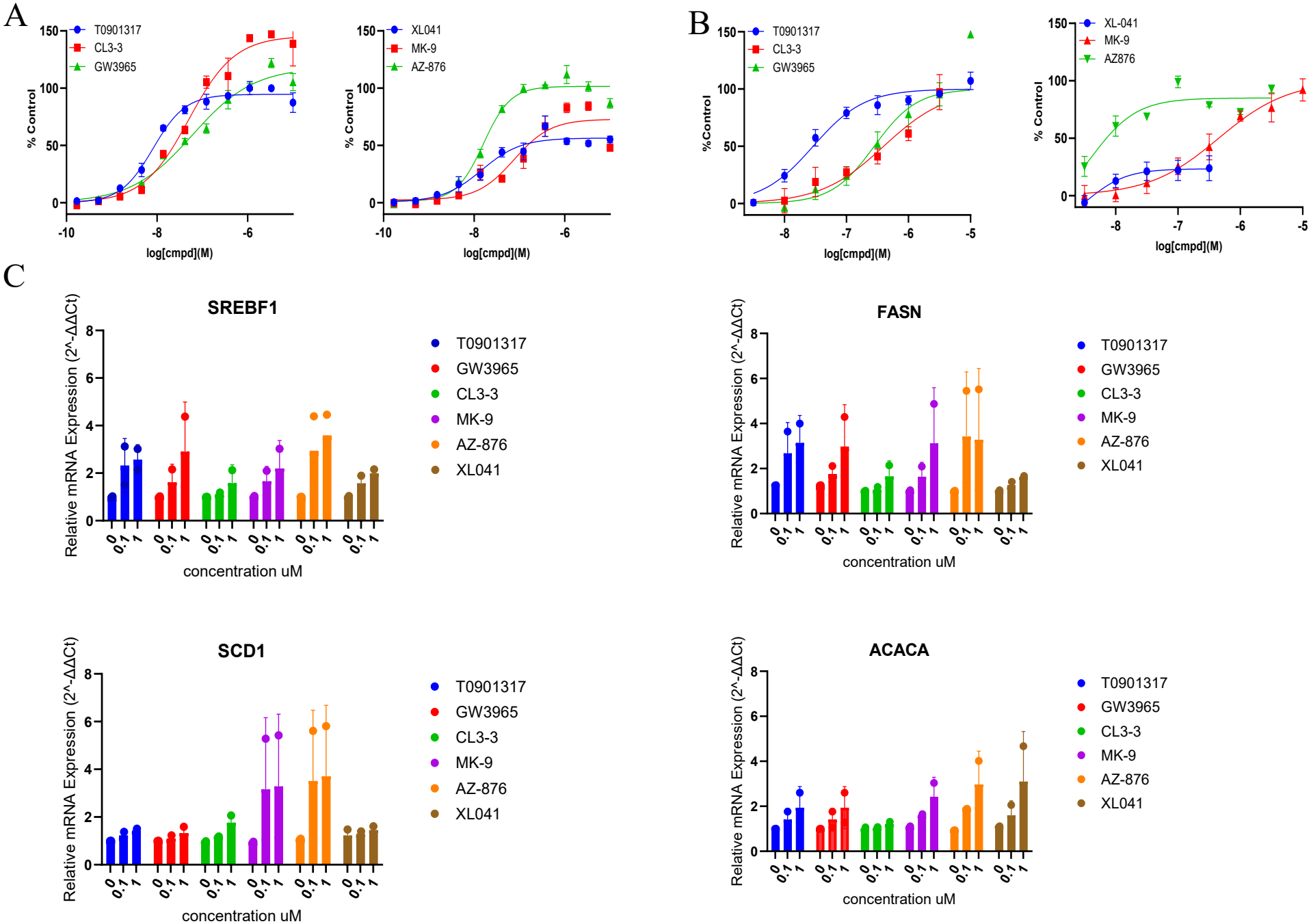
LXR activation mediates beneficial effects along with unwanted lipogenesis in liver. (A). Representing 11points concentration response of T0901317, GW3965, CL3-3, AZ876, MK-9, XL041 in CCF STTG1 ABCA1-luciferase assay. (B). Representing 8 points dose response of the LXR agonists in HepG2 SRE-luciferase assay. (C). Showing the mRNA expression of the LXR agonists for SREBF1, FASN, SCD1, and ACACA (lipogenic genes) in HepG2 cells.

**Table 1.** EC50 (uM) values for the selected LXR agonists in both cellular reporter assays.

| **Compound** | **ABCA1-luciferase EC<sub>50</sub> (uM), (pEC50)** | **SRE-luciferase EC<sub>50</sub> (uM), (pEC50)** |
|---|---|---|
| T0901317 | 0.008 (-8.1 ± 0.05) | 0.029 (-7.54 ± 0.07) |
| GW3965 | 0.06 (-7.2 ± 0.15) | 0.28 (-6.55 ± 0.21) |
| CL3-3 | 0.05 (-7.3 ± 0.08) | 0.4 (-6.4 ± 0.13) |
| XL041 | 0.15 (-7.8 ± 0.17) | 4.21 (-5.39 ± 1.03) |
| MK9 | 0.076 (-7.2 ± 0.29) | 0.448 (-6.34 ± 0.05) |
| AZ876 | 0.016 (-7.8 ± 0.08) | 0.008 (-8.09 ± 0.28) |

Earlier NLAI discovery used an SREBF1-promoter reporter to counterscreen hepatic transcriptional responses.^33^ LXR activation can influence lipogenic genes directly and through SREBP-dependent regulation.^8, 35^ SREBP1c is synthesized as an endoplasmic reticulum-associated precursor that undergoes SCAP-dependent transport and proteolytic processing to generate an active transcription factor.^35^ To assess transcription downstream of this regulatory axis, we used HepG2 cells expressing an SRE-driven nanoluciferase reporter.^14^ Because SRE-dependent transcription is a pathway readout, changes in this signal alone do not identify a specific SREBP isoform or establish a change in lipid synthesis.

All six agonists also activated the HepG2 SRE reporter (**Figure 2B**). T0, GW3965, and CL3-3 approached the reference response at higher concentrations. AZ876 was potent in both reporter assays. XL041 demonstrated potent activation of SRE with a partial agonist response. Thus, some compounds displayed concentration-dependent separation between the two reporter responses, but none was uniformly inactive in the hepatic SRE assay. Since the ABCA1 and SRE reporters were measured in different cell lines, this comparison describes functional separation across assay systems rather than receptor or tissue selectivity by itself.

Endogenous gene expression provided a complementary assessment (**Figure 2C**). T0 and GW3965 increased several components of the lipogenic transcriptional program, including SREBF1 and FASN. CL3-3 also increased selected lipogenic transcripts despite its favorable lipogenic profile in mice. MK9 and AZ876 produced particularly evident FASN and SCD1 responses. The concentration-dependent magnitude and pattern of gene induction varied between compounds. These results support gene-dependent activation rather than a uniform increase in every lipogenic transcript.

Coregulator TR-FRET profiling further illustrated the diversity of LXR pharmacology (**Figure S1A, B**).^14^ T0, GW3965, CL3-3, and AZ876 generally increased SRC1-associated signals, with SMRT2 responses varying with isoform and assay configuration. MK9 produced relatively little SRC1 recruitment at LXRα but a stronger response at LXRβ. XL041 displayed a distinct pattern, including increased SMRT2-associated signal in some assay configurations. These observations identify different receptor–coregulator response profiles, but do not establish that a particular profile predicts hepatic sparing. Compounds with different biochemical signatures nevertheless activated hepatic transcriptional responses.

The overlapping ABCA1-inducing and hepatic lipogenic responses observed with the selected agonists highlight the need for complementary approaches toward the NLAI objective. Potential strategies include liver-sparing LXRβ-selective agonists,^12^ ligands that favor differential corepressor stabilization in the liver,^14^ and drug metabolism and pharmacokinetics (DMPK)-guided optimization to achieve favorable tissue exposure or disposition.^15^ Here, we investigated an additional strategy: combining an ABCA1-inducing LXR agonist with a small molecule corrector that attenuates unwanted hepatic lipogenic responses while preserving the desired ABCA1 response (**Figure 1D**). Candidate correctors could act through nuclear receptors other than LXR, such as FXR, or through targets outside the nuclear receptor family. We therefore evaluated selected non-LXR nuclear receptor ligands before extending the investigation to phenotypic screening of drug and bioactive compound collections. This framework allowed us to assess whether combination pharmacology could provide functional separation between the beneficial and unwanted transcriptional consequences of LXR activation.

### 3. FXR agonists produce gene-dependent correction of GW3965-induced lipogenic transcription

One potential corrector strategy involves targeting nuclear receptors other than LXR to modulate the downstream lipogenic response. Nuclear receptor pathways intersect in the regulation of lipid metabolism,^36, 37^ providing opportunities to attenuate adverse transcriptional effects through an alternative receptor. We prioritized farnesoid X receptor (FXR) agonists because of experimental evidence linking FXR activation to repression of the LXR–SREBP-1c lipogenic pathway. Watanabe et al. demonstrated that FXR activation suppresses SREBP-1c expression through a pathway involving small heterodimer partner (SHP). In mice, cholic acid coadministration attenuated T0901317-induced lipogenic gene expression while maintaining the induction of selected cholesterol transport genes, including ABCA1.^17^ Furthermore, Miyazaki et al. reported that FXR ligands, including obeticholic acid (OCA), reduced LXR agonist-induced triglyceride accumulation and lipogenic gene expression in cultured hepatocytes.^38^ These findings provided a specific mechanistic rationale for evaluating FXR agonists as candidate correctors, without implying that other nuclear receptor classes lack potential.

We evaluated OCA and linafexor in the CCF-STTG1 ABCA1-luciferase and HepG2 SRE-luciferase reporter assays in combination with GW3965 at 2 µM (**Figure 3A**). Linafexor produced no changes in the plotted ABCA1 response across most concentration range, whereas the SRE response increased at the highest concentrations. OCA produced modest increases in both plotted reporter responses. These concentration-response profiles were complemented by endogenous gene-expression measurements to determine whether either combination attenuated GW3965-induced lipogenic transcription.

**Figure 3:**
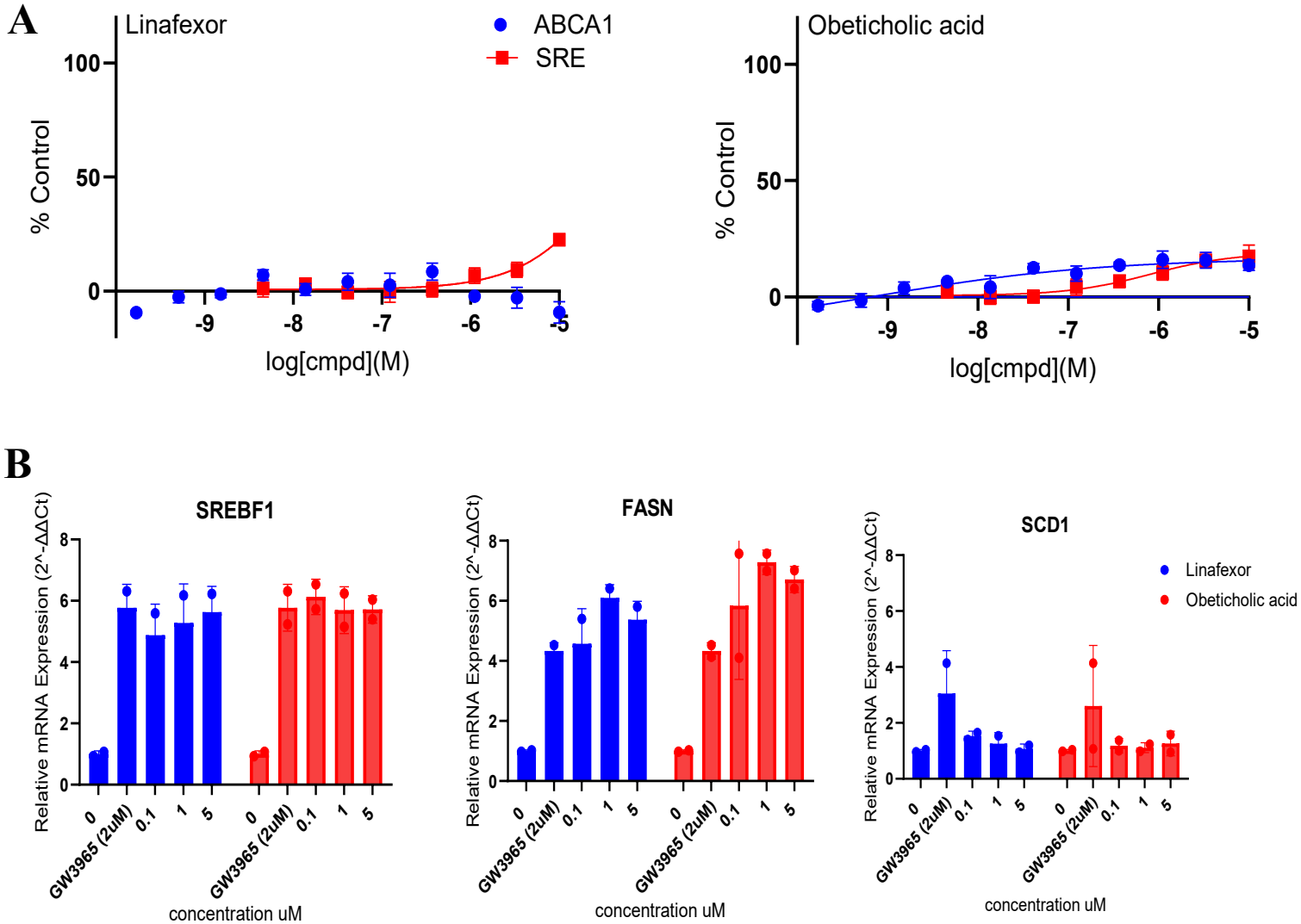
Evaluation of FXR agonists as candidate correctors of LXR agonist-induced lipogenic transcription. (A). Representing the dose response of Linafexor and Obeticholic acid respectively in CCF STTG1 ABCA1-luciferase and HepG2 SRE-luciferase reporter assays in combination with GW3965 (2uM). (B). Real time PCR data showing 3 points dose response of FXR agonists in lipogenic genes expression in combination with GW3965 (EC90 at 2uM) in HepG2 cells.

In HepG2 cells, co-treatment with either FXR agonist produced distinct effects across the three lipogenic transcripts examined (**Figure 3B**). GW3965 increased SREBF1 expression, and this elevation largely persisted during co-treatment with linafexor or OCA at 0.1, 1, and 5 µM. Neither compound produced a clear concentration-dependent reduction in SREBF1 expression. Similarly, neither consistently reduced the GW3965-induced FASN response; the mean FASN expression levels during co-treatment were generally comparable to or higher than those observed with GW3965 alone.

In contrast, both compounds reduced the mean SCD1 expression levels relative to their respective GW3965-only controls. Linafexor showed a progressive reduction across the tested concentrations, with expression approaching the vehicle-control level at 5 µM. OCA also lowered the mean SCD1 response at all three concentrations, although the response was not clearly concentration dependent. These results indicate a gene-dependent corrective effect, with attenuation of SCD1 expression occurring without a corresponding suppression of SREBF1 or FASN. The single-agent experiments further showed modest, concentration- and gene-dependent changes in these transcripts, with neither FXR agonist producing a reduction below vehicle-control expression (**Figure S2A**).

To assess whether these effects were accompanied by modulation of LXR coregulator interactions, we examined SRC1 recruitment and SMRT2 association with LXRα and LXRβ in the presence and absence of GW3965 (**Figure S2B, C**). Both compounds produced largely flat concentration-response profiles. Linafexor showed a small upward shift in the LXRα–SRC1 signal at the highest concentrations when tested alone, but neither compound perturbed the GW3965-associated coregulator recruitment profiles.

Collectively, OCA and linafexor showed partial correction of GW3965-induced transcription through a reduction in SCD1 expression, but neither achieved coordinated suppression across the measured lipogenic genes. Because SHP induction was not assessed in these experiments, the differential transcriptional responses cannot be assigned to an FXR/SHP-dependent mechanism. These findings define the limitations of the tested combinations under the conditions examined and support extending the search to additional corrector mechanisms.

The limited and gene-dependent correction observed with FXR agonists prompted us to broaden our search to small molecules acting through alternative mechanisms. We therefore selected libraries of FDA-approved drugs and natural products to identify candidate correctors of LXR agonist-induced lipogenic signaling. To evaluate these compounds systematically, we designed and optimized a screening platform combining the HepG2 SRE-luciferase assay with a complementary CCF-STTG1 ABCA1-luciferase counterscreen. This approach aimed to identify compounds that attenuate the lipogenic reporter response while preserving LXR agonist-induced ABCA1 reporter activity.

## 4. HepG2 SRE-luciferase screening platform

### 4.1 HTS Assay Development and Optimization

After initial characterization of constructs and cell lines, we utilized a stable HepG2 sterol regulatory element (SRE)-luciferase reporter assay modeled on an established HepG2 SRE screening platform.^33^ Assay optimization focused on adapting the assay to a 384-well format and identifying the optimal cell density to maximize assay performance, as assessed by the Z′ factor (**Figure 4A**). Comparison of concentration-response curves for the reference LXR agonist CL3-3 in 96- and 384-well formats demonstrated comparable assay responses, with approximately 2.5-fold greater apparent potency and 20% higher maximal efficacy observed in the 384-well format (**Figure 4B**). Evaluation of two cell seeding densities (625 and 1,250 cells/well) in the 384-well format demonstrated acceptable assay performance at both densities. Based on the observed signal separation and Z′ values (0.40–0.46), an intermediate density of 750 cells/well was selected for subsequent HTS validation studies as a balance between assay performance and cell usage.

**Figure 4:**
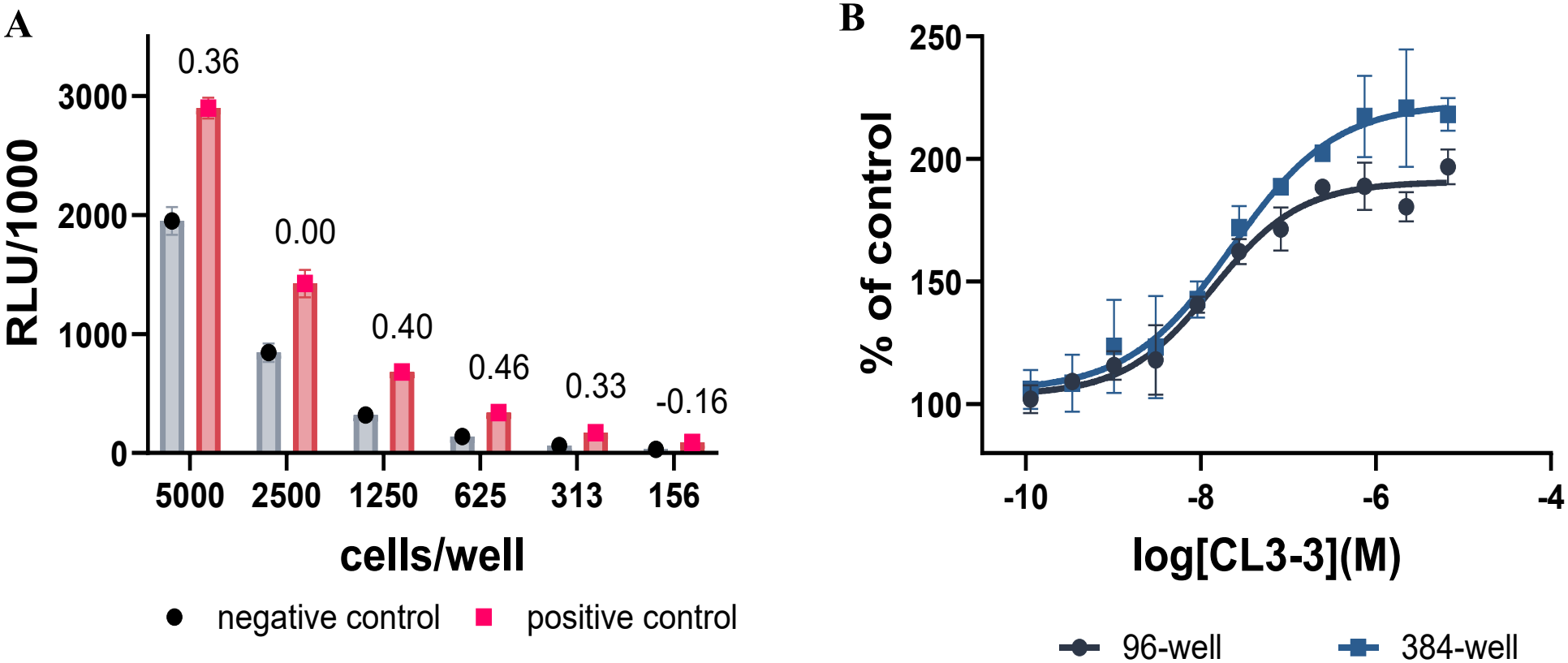
Assay optimization and validation. (A). Comparison of concentration-response curves for the reference LXR agonist CL3-3 in 96- and 384-well plate formats. The 384-well format exhibited 2.8-fold greater apparent potency and 17% higher maximal efficacy relative to the 96-well format, while maintaining a similar overall concentration-response profile. (B). Evaluation of cell density for the 384-well assay format. High (cells treated with 3uM CL3-3) and low (vehicle-treated cells) signals were measured at varying cell densities. Assay quality was assessed using the Z′ factor, with values indicated above each corresponding pair of columns.

### 4.2. HTS Validation

The assay was evaluated according to recommendations outlined in the Assay Guidance Manual (AGM) developed through a collaboration between Eli Lilly & Company and the National Center for Advancing Translational Sciences (NCATS), National Institutes of Health (NIH).^39^ Plate uniformity and signal variability were evaluated using full 384-well plates containing interleaved high, mid, and low signal controls. High- and mid-signal wells contained CL3-3 at EC90 (0.36 µM) and EC45 (0.177 µM) concentrations, respectively, while low-signal wells contained vehicle alone. Each plate was populated with alternating two-column blocks of high, mid, and low signal controls (HML), with the starting position shifted between plates (HMLHML…, MLHMLH…, or LHMLHM…). Three plates were evaluated in each of three independent experiments conducted on separate days using independently prepared reagents, yielding a total of nine plates. Data were evaluated for spatial uniformity, plate-to-plate and day-to-day variability, and assay quality, including Z′ (**Figure 5**).

**Figure 5:**
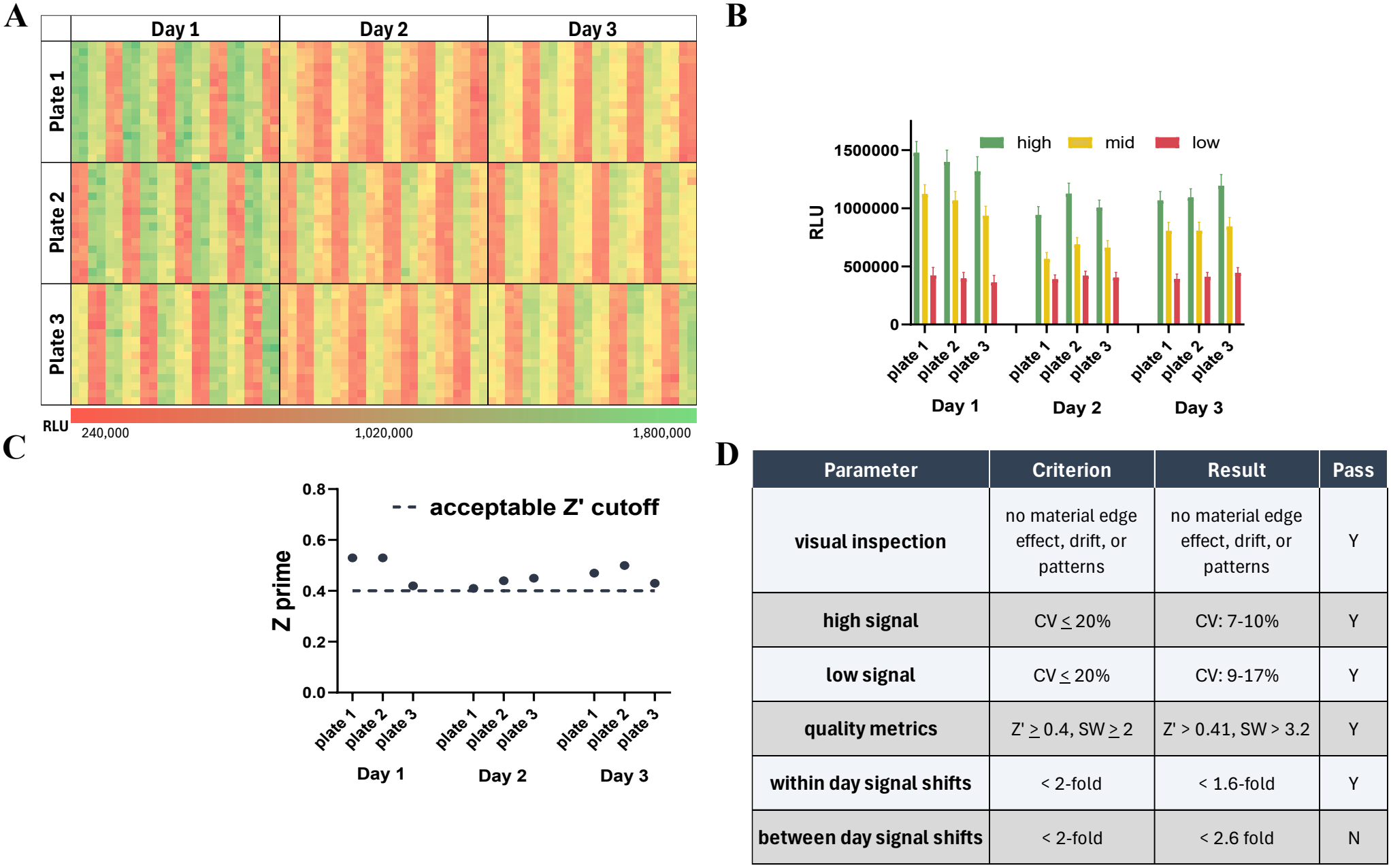
HTS assay validation according to NIH/NCATS Assay Guidance Manual criteria. (A). Heat maps showing the spatial distribution of High, Mid, and Low control signals across three 384-well plates in each of three independent experiments performed on separate days. Plates were visually inspected for spatial uniformity, including edge effects and directional signal drift. (B). High, Mid, and Low control signals across plates and independent experiments, expressed as relative luminescence units (RLU). Bars represent mean ± SD; n=32. (C). Z′ factors calculated independently for each plate. All nine plates exceeded the recommended acceptance threshold of 0.4. (D). Summary of assay performance relative to the recommended NIH/NCATS HTS validation criteria. The assay met the specified criteria for spatial uniformity, signal variability, assay quality (Z′ and signal window), and within-day reproducibility. Between-day reproducibility showed a 2.6-fold shift, exceeding the recommended twofold threshold.

All nine plates demonstrated acceptable assay quality, with Z′ factors exceeding 0.4 and high- and low-signal CVs below 20%. Visual inspection of plate heatmaps revealed no substantial spatial effects, and within-day signal variability remained below the recommended twofold threshold. A modest increase in between-day variability was observed, with a 2.6-fold shift in normalized Mid signal, slightly exceeding the recommended twofold acceptance criterion. Despite this deviation, consistently acceptable Z′ factors across all nine plates demonstrated that adequate separation between positive and negative control populations was maintained across independent experiments.

### 4.3. HTS

Following assay optimization and HTS validation, a primary high-throughput screen was conducted against 2082 compounds from two chemical collections, including the FDA-approved drug library (1729 compounds), and an NCI natural product library (353 compounds). Compounds were screened at a final concentration of 5 µM, alongside 32 positive and 32 negative control wells per plate.

Prior to calculating plate quality metrics, the eight corner wells of each plate were excluded to mitigate observed edge effects, along with any wells exhibiting a RLU value of zero, which were presumed to reflect technical artifacts. Across the screening campaign, Z′-factor values were generally at or near the predefined acceptance threshold of 0.4 (mean Z’-factor = 0.38 + 0.04), indicating adequate assay performance for screening.^40^ Although Z′ values were below the conventional benchmark of 0.5 for an excellent assay, SSMD values between 5.85 and 7.34 indicated strong separation between positive and negative control populations, providing complementary support for assay performance (**Figure 6**).^41^

**Figure 6:**
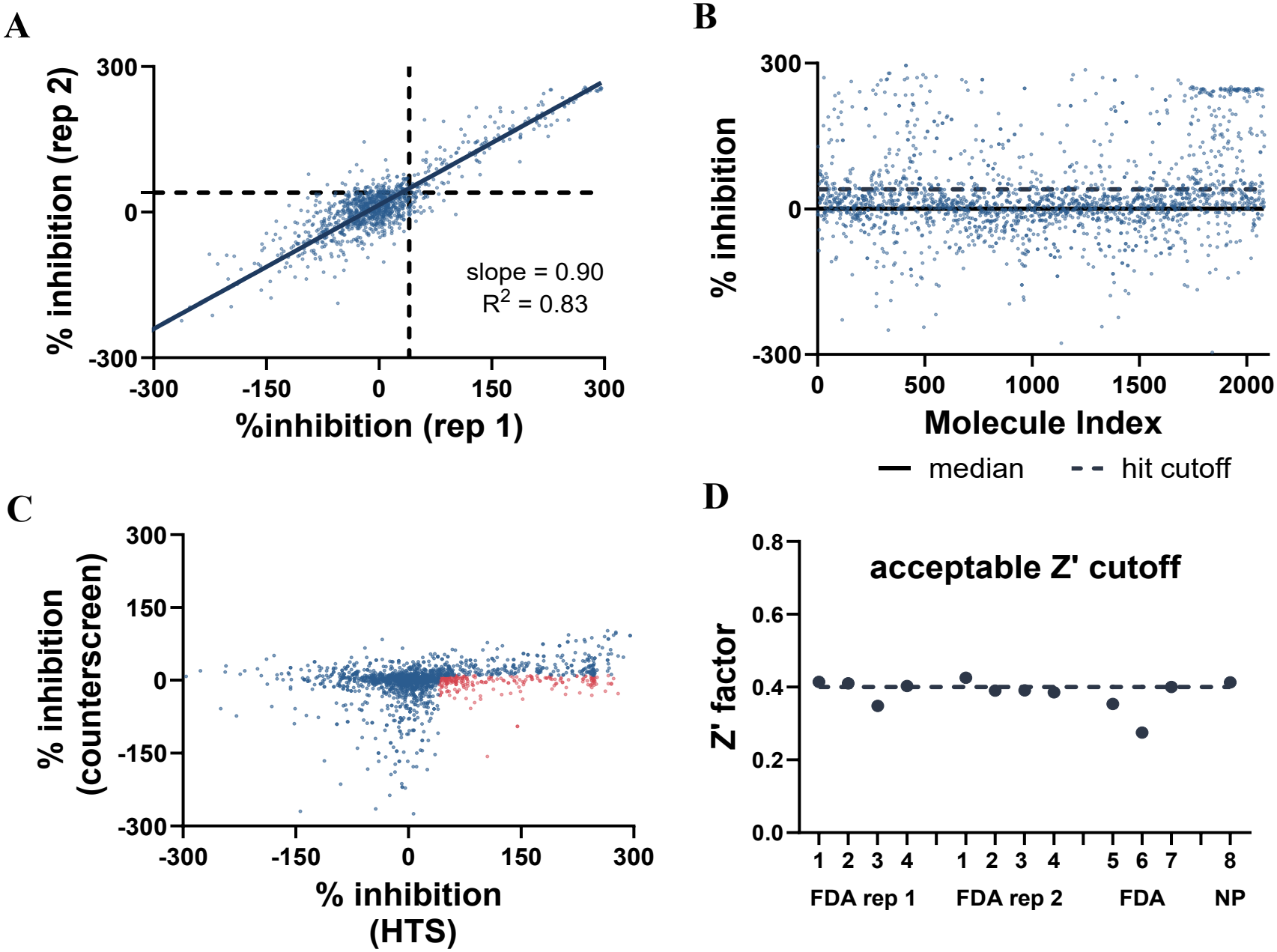
High Throughput Screening. (A). Reproducibility of primary screening results. Percentage inhibition values from two independent measurements are plotted against each other for a randomly selected subset of compounds from the FDA-approved drug collection tested in duplicate. Dashed lines represent the 40% inhibition threshold used to define primary screening hits. (B). Primary screening results from the HepG2 SRE-luciferase assay. Percentage inhibition is shown for compounds from the FDA-approved drug and natural product collections screened at 5 µM. Data from the two collections are combined, with compounds tested in duplicate represented as a single point (mean % inhibition). The solid navy line indicates the median % inhibition across all compound wells, and the dashed line indicates the 40% inhibition threshold used to define primary screening hits. (C). Evaluation of compound activity in a cell viability counterscreen. Percentage inhibition in the primary HepG2 SRE-luciferase assay is plotted against percentage inhibition in a HepG2 cell viability assay measured using CellTiter-Glo. Data points plotted in red represent primary screening hits >40% inhibition in the HepG2 SRE-luciferase assay and < 10% inhibiton in the CellTiter-Glo cell viability counterscreen. (D). Assay performance across the screening campaign. Z′-factor values were calculated for individual screening plates. Plates 1–4 and 5–8 represent the two replicate sets of the FDA-approved drug collection; plates 9–11 represent the remaining compounds in the FDA-approved collection; and plate 12 represents the natural product collection. The horizontal dashed line indicates the assay acceptance threshold of Z′ ≥ 0.4. Note: For visualization purposes, the displayed percentage inhibition ranges in panels A–C were limited to 300%, excluding a small number of data points with higher values.

### 4.4. Hit selection and triage

Primary hits were defined using a selection threshold of >40% and <125% inhibition, yielding 301 initial hits across all libraries (overall hit rate of 14%). Concurrent with the primary screen, a cell viability counterscreen was performed to identify and eliminate generally cytotoxic compounds. The 201 primary hits (118 FDA-approved drugs, 83 natural products) exhibiting selective activity (>40% HepG2 SRE luciferase, <10% HepG2 CTG counterscreen) were further triaged based on medicinal chemistry criteria, specifically evaluating chemical tractability, synthetic accessibility, and overall structural attractiveness while deprioritizing known pan-assay interference compounds (PAINS) and reactive functional groups. Notably, the natural product collection exhibited an exceptionally high apparent hit rate (24%), likely reflecting non-specific or cytotoxic effects common to complex natural product scaffolds. Consequently, this collection was stringently filtered, and only a single compound (17-AAG) was selected for further investigation. In total, 15 prioritized hits were advanced to secondary confirmation and concentration–response testing.

## 5. Prioritized compounds show different degrees of separation between SRE and ABCA1 reporter responses

### 5.1. Screening identifies candidate correctors with differential effects on SRE and ABCA1 reporter activity

To identify candidate correctors beyond nuclear receptor ligands, we screened for compounds that attenuated the HepG2 SRE-luciferase response induced by CL3-3 at its EC₉₀ concentration (0.36 µM) (**Figure 7A**). The screening workflow incorporated a cytotoxicity assessment and a complementary CCF-STTG1 ABCA1-luciferase counterscreen to prioritize compounds that suppressed the lipogenic reporter response while preserving ABCA1 reporter activity. Concentration-response evaluation identified avacopan, lenvatinib, and tezacaftor from the FDA-approved compound library, together with 17-AAG from the natural product library, as candidates for further characterization.

**Figure 7:**
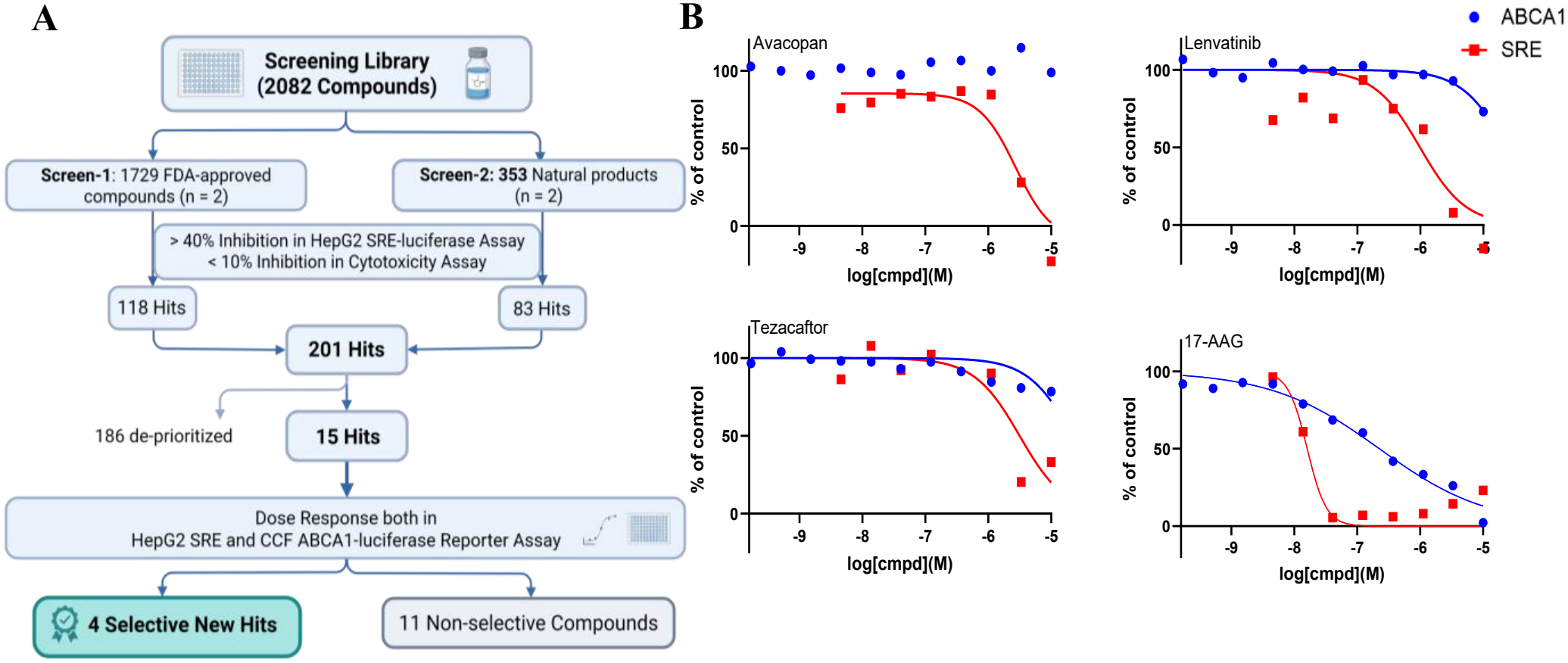
Identification of small-molecule correctors of LXR agonist-induced lipogenic signaling. (A). Representing the schematic flow of our screening for FDA-approved compounds library and natural products and their derivatives library using the HepG2 SRE-luciferase assay for the screening and CCF STTG1 ABCA1-luciferase assay for the counterscreening. (B). Four selective hits after concentration dependent validation from our CCF STTG1 ABCA1-luciferase (Blue) and HepG2 SRE-luciferase (Red) reporter assay, three from the FDA-approved librar- Avacopan, Lenvatinib, Tezacaftor, and one from the natural products library 17-AAG

The four compounds displayed different degrees of selective separation between their effects on the two reporters (**Figure 7B**). Avacopan reduced SRE-luciferase activity at higher concentrations while maintaining ABCA1-luciferase activity close to the reference-control level throughout the tested range. Lenvatinib and tezacaftor also produced concentration-dependent reductions in SRE reporter activity, accompanied by smaller reductions in ABCA1 reporter activity at the highest concentrations. These profiles supported preferential suppression of the lipogenic reporter response within defined concentration ranges. 17-AAG inhibited the SRE reporter at lower concentrations than those required to suppress the ABCA1 reporter; however, ABCA1 activity was also inhibited at higher concentrations. Thus, the screening platform identified compounds with differing windows of separation between SRE inhibition and preservation of ABCA1 reporter activity. Because the reporters were measured in different cell lines, these findings establish functional selectivity within the screening system. Endogenous gene-expression measurements were used to determine whether the reporter responses translated into attenuation of lipogenic transcription.

### 5.2. Candidate correctors attenuate LXR agonist-induced lipogenic gene expression

We examined the effects of the selected compounds on endogenous lipogenic transcripts in HepG2 cells, initially in the presence of CL3-3, since this was used as the LXR agonist in the HTS itself. Tezacaftor, lenvatinib, and avacopan were evaluated at 0.1, 1, and 5 µM in combination with CL3-3 at 0.36 µM (**Figure 8A**). CL3-3 increased SREBF1, FASN, and SCD1 expression relative to the vehicle controls. Co-treatment with each candidate lowered the mean expression of these transcripts, although the magnitude and concentration dependence differed among compounds and genes.

**Figure 8:**
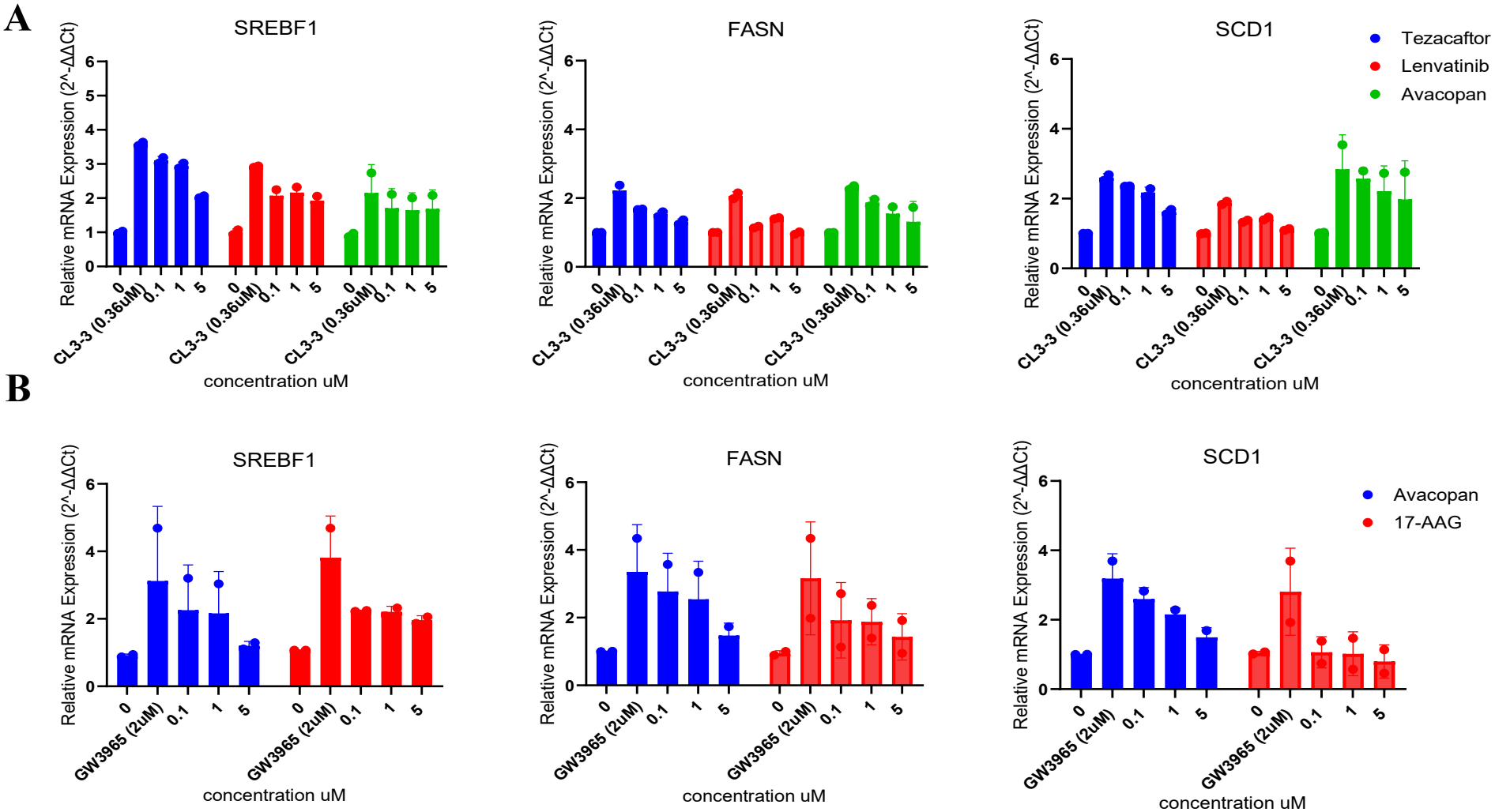
In-vitro validation of the four selective hits in HepG2 cells. (A). 3 points dose dependent rescue effect of lipogenic genes- SREBF1, FASN, SCD1 for Tezacaftor (Blue), Lenvatinib (Red), Avacopan (Green) in combination with CL3-3 (EC90 at 0.36uM). (B). Showing the dose dependent rescue effect of lipogenic genes for Avacopan (Blue), and 17-AAG (Red) in combination with GW3965 (2uM).

Tezacaftor produced progressively lower SREBF1, FASN, and SCD1 expression across the tested concentrations, with the greatest attenuation at 5 µM. Lenvatinib also reduced all three transcripts relative to CL3-3 alone, although the FASN response was weakly concentration dependent. Avacopan lowered the mean expression of all three genes, with clearer attenuation of FASN and SCD1 at the higher concentrations. SREBF1 expression also decreased during avacopan co-treatment, but the response was not monotonic. These results extended the reporter findings to endogenous transcription and demonstrated correction across several components of the lipogenic gene-expression program.

To assess activity against an LXR agonist, widely used as a control in the literature, avacopan and 17-AAG were evaluated in combination with GW3965 at 2 µM (**Figure 8B**). Avacopan produced progressively lower mean SREBF1, FASN, and SCD1 expression as its concentration increased, with the strongest effects at 5 µM. At this concentration, transcript levels approached the vehicle-control values, although the extent of correction differed among genes. 17-AAG also reduced all three transcripts relative to GW3965 alone. Its effect was particularly pronounced for SCD1, for which mean expression approached or fell below the vehicle-control level across the tested concentrations. SREBF1 remained above baseline, whereas FASN showed a progressive reduction with increasing 17-AAG concentration.

The corresponding single-agent experiments revealed differences in basal transcriptional effects (**Figure S3**). Tezacaftor and avacopan produced modest changes relative to the vehicle-control levels. Lenvatinib lowered basal expression, particularly FASN and SCD1, while 17-AAG reduced all three transcripts at the concentrations shown. Consequently, the co-treatment effects of lenvatinib and 17-AAG may include suppression of basal lipogenic transcription as well as attenuation of the agonist-induced response. Nevertheless, the endogenous measurements support the ability of these candidates to reduce elevated lipogenic gene expression, with avacopan demonstrating activity in combination with both CL3-3 and GW3965.

### 5.3. Protein analyses and LXR coregulator assays further characterize avacopan and 17-AAG

17-AAG was subsequently examined by western blotting to determine whether the transcriptional effects were accompanied by changes in lipogenic protein expression (**Figure 9**). 17-AAG altered the protein expression of cells treated with GW3965. FASN and SCD1 band intensities were lower at 1 and 5 µM 17-AAG than with GW3965 alone. The SREBP1 expression was also lowered by co-treatment with 17-AAG. The protein responses therefore provided partial support for the transcriptional findings. Confounding these observations, 17-AAG alone significantly reduced levels of FASN, SCD1, and precursor and mature SREBP1, requiring further interrogation.

**Figure 9:**
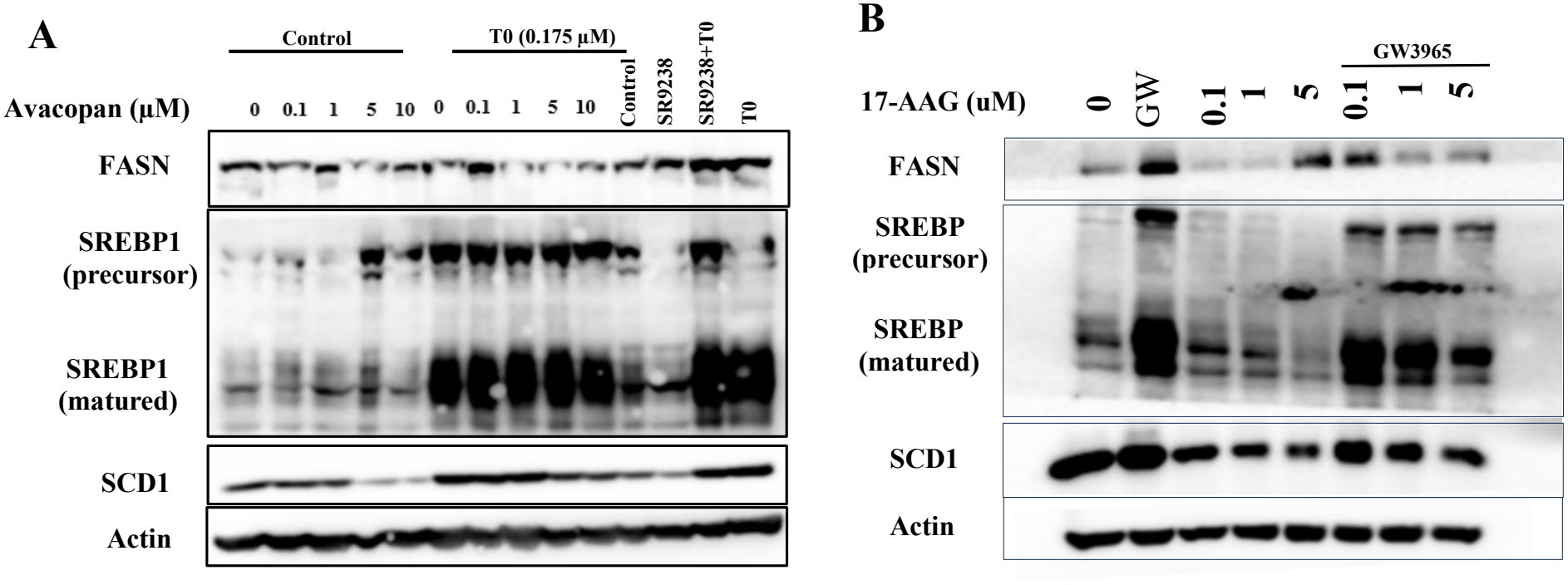
In-vitro validation of Avacopan and 17-AAG in HepG2 cells via western blot. (A). 4 points dose response of Avacopan with and without T0901317 (EC90 at 0/175uM) showing the protein expression of FASN, SREBP1 (precursor and/or matured), SCD1, and bActin. (B). 3 points dose response of 17-AAG with and without GW3965 (2uM) showing the protein expression of FASN, SREBP1, SCD1, and bActin via western blot in HepG2 cells.

The identification of 17-AAG provides a mechanistic rationale for investigating regulation of the SREBP pathway through HSP90. Kuan et al. reported that HSP90 stabilizes the SCAP–SREBP complex and that HSP90 inhibition with 17-AAG promotes SREBP degradation, accompanied by reduced SREBP target-gene expression in HepG2 cells.^42^ This mechanism offers a plausible explanation for the observed transcriptional effects, but disruption of HSP90–SREBP interactions and accelerated protein degradation were not directly measured in the present experiments.

To investigate whether avacopan and 17-AAG directly altered the tested LXR coregulator interactions, we evaluated SRC1 recruitment and SMRT2 association with LXRα and LXRβ, both alone and in combination with GW3965 (**Figure S4**). Neither compound produced significant concentration-dependent changes when tested alone or in the presence of GW3965. These findings suggest that the cellular corrective effects are independent of direct interaction with LXR.

Together, the reporter, gene-expression, and protein measurements support the feasibility of identifying small molecules that attenuate LXR agonist-associated lipogenic signaling while preserving ABCA1 reporter activity within an appropriate concentration range. Avacopan showed the clearest preservation of ABCA1 reporter activity, whereas 17-AAG provided a candidate for investigating HSP90-dependent regulation of the lipogenic pathway. The differences among compounds, transcripts, and proteins emphasize that corrector activity depends on concentration and experimental readout.

### 6. Implications for achieving the NLAI objective through combination pharmacology

The comparative agonist data show that compounds with different structures and coregulator profiles can retain ABCA1-inducing activity while activating hepatic lipogenic transcription in vitro. These findings support evaluating the NLAI objective through functional responses rather than assuming that isoform selectivity, coregulator behavior, or an animal lipid profile alone predicts hepatic sparing. Combining an ABCA1-inducing agonist with a corrector provides a complementary route in which the two activities can be assessed separately.

The tested FXR agonist combinations did not consistently attenuate GW3965-induced SREBF1 and FASN expression. Phenotypic screening broadened the search to compounds with other established targets and identified reporter-prioritized candidates, including avacopan, lenvatinib, tezacaftor, and the additional bioactive lead 17-AAG. The endogenous-gene follow-up supports selected avacopan and 17-AAG responses in HepG2 cells. Together, these results provide in vitro support for a corrector-based combination approach to the NLAI objective. Reporter separation and selected endogenous-gene responses justify further evaluation of prioritized compounds, while model dependence and incomplete mechanistic characterization define the next steps toward therapeutic development.

## Limitations of the study

This study provides cellular evidence supporting the use of small-molecule correctors to attenuate LXR agonist-associated lipogenic signaling, but several limitations define the scope of its conclusions. First, the screening strategy primarily assessed transcriptional responses using luciferase reporters and endogenous gene-expression measurements. Although these complementary approaches identified compounds that reduced lipogenesis-associated transcription, they do not directly establish reduced fatty acid synthesis or triglyceride accumulation. Western blotting extended the analysis to lipogenic proteins, but the responses differed among FASN, SCD1, and precursor and mature SREBP1. Direct measurements of de novo lipogenesis, intracellular triglycerides, and lipid accumulation are therefore needed to determine the metabolic consequences of agonist–corrector co-treatment.

Secondly, preservation of the intended beneficial activity was assessed using the CCF-STTG1 ABCA1-luciferase reporter. Maintenance of reporter activity does not necessarily demonstrate preservation of endogenous ABCA1 mRNA, protein abundance, membrane localization, or cholesterol efflux. Furthermore, the ABCA1 and SRE reporters were evaluated in different cell lines. The observed separation therefore establishes functional selectivity within the assay platform rather than tissue selectivity. Confirmation of preserved ABCA1 protein expression and cholesterol efflux, together with evaluation of APOE lipidation in relevant glial models, will be necessary to establish that the combinations retain the cholesterol transport-related activity underlying the NLAI objective.

Thirdly, corrective activity depended on the compound, concentration, agonist, and measured endpoint. Avacopan maintained ABCA1 reporter activity across the tested concentration range while suppressing the SRE reporter at higher concentrations. In contrast, lenvatinib, tezacaftor, and particularly 17-AAG also reduced ABCA1 reporter activity as their concentrations increased. Their apparent selectivity is consequently restricted to defined concentration ranges. Endogenous transcriptional responses also differed: the FXR agonists attenuated the GW3965-associated SCD1 response without coordinated suppression of SREBF1 and FASN, whereas the screening-derived candidates reduced multiple lipogenic transcripts. Some candidates also lowered basal transcript expression, indicating that their co-treatment effects may include broader suppression of lipogenic transcription. These findings require further evaluation alongside matched viability measurements and concentration-response analyses to establish useful functional windows.

Fourthly, the mechanisms responsible for correction remain unresolved. The largely maintained LXR coregulator profiles suggest that avacopan and 17-AAG do not perturb the LXR:coregulator complex. The established pharmacology of the compounds does not demonstrate that their recognized targets mediate the observed correction. In particular, the present data do not establish disruption of HSP90–SREBP interactions, accelerated SREBP degradation, or selective inhibition of SREBP maturation by 17-AAG. Finally, the screen sampled a defined collection of FDA-approved compounds and natural products rather than the full range of potential corrector mechanisms. Initial cytotoxicity filtering reduces the likelihood of selecting overtly toxic compounds but does not exclude sublethal stress, delayed toxicity, or broader effects on transcription and protein synthesis.

## Conclusion

The NLAI objective requires preservation of beneficial ABCA1-associated activity while limiting the hepatic lipogenic responses accompanying LXR activation. This study investigated a complementary strategy in which an LXR agonist is combined with a small-molecule corrector. Evaluation of OCA and linafexor demonstrated that modulation of an alternative nuclear receptor can produce gene-dependent effects: both compounds attenuated the GW3965-associated SCD1 response, but neither achieved coordinated suppression of SREBF1 and FASN under the conditions examined. These findings motivated a broader phenotypic search for compounds capable of separating the desired and unwanted transcriptional responses.

Screening of 2,082 library entries, comprising 1,729 FDA-approved drugs and 353 natural products identified avacopan, lenvatinib, tezacaftor, and 17-AAG as candidates with differing degrees of separation between SRE inhibition and preservation of ABCA1 reporter activity. Follow-up experiments demonstrated attenuation of multiple LXR agonist-induced lipogenic transcripts in HepG2 cells. Avacopan showed the clearest preservation of ABCA1 reporter activity and reduced lipogenic gene expression in combination with both CL3-3 and GW3965. 17-AAG also attenuated endogenous lipogenic transcription, although suppression of ABCA1 reporter activity at higher concentrations limited its functional window.

The unperturbed LXR coregulator profiles further suggested that their cellular effects were not accompanied by strong reversal of the measured agonist-associated coregulator responses. Together, these findings support the feasibility of correcting selected downstream consequences of LXR activation while retaining ABCA1 reporter activity within an appropriate concentration range.

The principal outcome is a screening and validation framework for identifying and characterizing candidate LXR agonist–corrector combinations. Establishing preserved cholesterol transport, reduced lipid synthesis, and causal mechanisms will be essential for advancing these cellular findings toward the development of nonlipogenic ABCA1-inducing therapies.

## Materials and Methods

### Materials and reagents

384-well, white clear tissue culture plates (Greiner 781098), dilution plates (Costar 3363), Nano-Glo® Luciferase Assay System (Promega N1130), CellTiter-Glo® Luminescent Cell Viability Assay (Promega PAG7572), and ONE-Glo™ EX (Promega E8110) were purchased from Avantor (Radnor, PA). FluoroBrite™ DMEM (A1896701), TrypLE Express (Gibco 12604-013), Puromycin (Gibco A1113803), Penicillin/Streptomycin (Gibco 15140-122), Charcoal stripped FBS (Gibco A52567-01), Dulbecco’s phosphate-buffered saline (J67670.K2), PureLink RNA Mini Kit (12183020) and compound storage and pintool source plates (BC3384G) were purchased from Thermo Fisher Scientific (Waltham, MA). EMEM (30-2003) and RPMI 1640 (30-2001) were purchased from ATCC (Manassas, VA). Value FBS (Gibco A52567-01) was sourced from the University of Arizona Bio5 Media Center. 70 um nylon cell strainers (A1896701) were purchased from Fisher Scientific (Pittsburgh, PA). Dimethyl sulfoxide [DMSO] (472301) was purchased from Millipore Sigma (St. Louis, MO). LXR agonists GW3965, T0901317, XL041, MK9, and CL3-3 were synthesized in-house. RLT buffer (Qiagen),, NanoDrop 2000 Spectrophotometer (Thermoscientific), Greiner Bio-One, catalog no. 781098 (E25043J8),, Triton TM X-100 (TX1568-1), SuperScript VILO Master Mix (Invitrogen), Veriti 96 Well Fast Thermal Cycler (Applied Biosystems), TaqMan Universal PCR Master Mix (Applied Biosystems), SREBF1 (Hs01088691_m1), SCD (Hs01682761_m1), FASN (Hs01005622_m1), ACACA (Hs01046047_m1), HPRT1 (Hs02800695_m1), QuantStudio 3 (Applied Biosystems), sodium dodecyl sulfate–polyacrylamide gel electrophoresis (SDS-PAGE), Immun-BLOT® PVDF membrane (BIO-RAD#162-0177), PierceTM RIPA Buffer (Thermo scientific ZJ399378), Super Signal West Femto Luminal/Enhancer along with Super Signal West Femto Stable/Peroxid (Thermo scientific Z0385669), Azure biosystems 600, glutathione S-transferase (GST)-tagged LXRα or LXRβ (Thermo Fisher Scientific, PV4657/PV4660), anti-GST antibody (anti-GST-Tb; Cisbio/PerkinElmer, 61GSTTLA, lot 14A), streptavidin-conjugated XL665 (SA-XL665; Cisbio/PerkinElmer, 610SAXLB), biotinylated SRC1 peptide (SRC1-btn; AnaSpec, AS62152; Fisher Scientific, NC1565694), 384-well, low-volume, nonbinding black assay plate (Greiner Bio-One, 784900), T0901317 (T0; Enzo Life Sciences, 270-309-M010; VWR, 89147-616),

### Chemical libraries

A total of 2,082 library entries from two compound collections were screened. The TargetMol FDA collection (1483 unique compounds, 1729 samples) and a library of pure natural products (353) from the National Cancer Institute Program for Natural Products Discovery were obtained from the Arizona Center for Drug Discovery [ACDD] (Tucson, AZ). Compound libraries were stored frozen at 10mM in DMSO and thawed immediately prior to use.

### Cell Culture

Both CCF-STTG1 and HepG2 cell lines were sourced from ATCC (Manassas, VA) and maintained under standard humidified conditions (37 °C, 5% CO₂) following supplier protocols. CCF-STTG1 cells were grown in RPMI-1640 and HepG2 cells in EMEM; each basal medium was supplemented with 10% fetal bovine serum (FBS; Gibco A52567-01) and 1% penicillin/streptomycin (P/S; Gibco 15140-122).

### SRE-Luciferase Reporter Cell Creation

HepG2 reporter cells were established via co-transfection of the SRE (LDLR)-NlucP SuperPiggyBac Transposon and a separate Transposase plasmid (System Biosciences), followed by multi-passage expansion and antibiotic selection in 1.0 μg/mL puromycin. Leveraging constitutive GFP expression in the integrated cells, low- and high-expressing populations and/or clonal lines were isolated by FACS and benchmarked against the initial unfractionated stable pool. The population yielding the highest Z’ assay performance was selected for ongoing experiments and maintained as described above, supplemented biweekly with 1.0 μg/mL puromycin.

### SRE-Luciferase High Throughput Screening and Counterscreen Assays

Cells were subcultured into flasks containing charcoal stripped (CS) medium - EMEM with 10% charcoal-stripped FBS and 1% penicillin/streptomycin and maintained for 48 hours at 37 °C and 5% CO₂. Cells were washed with dPBS, detached with TrypLE, transferred to a 50 ml Falcon tube, and spun for 5 minutes at 200g before being reconstituted in CS medium, filtered through a 70 um nylon filter, and 750 cells/well dispensed into white, clear-bottom 384-well tissue culture plates and cultured for 24 hours at 37 °C and 5% CO₂. Medium was then aspirated, and test compounds were added by pintool transfer with a 384-pin array (FP8, V&P Scientific, San Diego, CA) integrated onto a Biomek NX liquid handler (Beckman Coulter Life Sciences, Indianapolis, IN), followed by the addition of an EC90 concentration (0.36 µM) of the LXR agonist CL3-3. After 24 hours, the medium was aspirated and luminescence was measured using the Nano-Glo® Luciferase Assay System on a CLARIOstar® Plus plate reader (BMG Labtech, Ortenberg, Germany). A counterscreen was performed in a parallel set of plates, using the CellTiter-Glo® Luminescent Cell Viability Assay to assess cell viability. Each assay plate contained blocks of negative control (no compound) and positive control (no CL3-3) wells. Data were processed in CDD Vault (Collaborative Drug Discovery, Burlingame, CA) by normalizing raw readings to percent inhibition, and assay performance across the HTS campaign was monitored via Z’, a metric for determining assay robustness.^40^

### SRE-Luciferase Concentration-response Assays

To determine compound IC50 values, plates were handled and measurements performed largely as described above, with compound dilutions prepared in CS medium and added to assay plates. Data were normalized to negative controls and fitted using a four-parameter logistic nonlinear regression analysis using Graphpad Prism software (Boston, MA).

### Data Analysis

Raw data expressed as relative luminescence units (RLU) was normalized to % inhibition using the following formula:

% inhibition = 100-((sample well RLU-positive control RLU)/ (negative control RLU-positive control RLU)) *100

Hits were defined as compounds showing > 40% and <125% inhibition in the SRE-Luciferase assay and < 10% inhibition in the cell viability counterscreen.

The assay quality metric Z’ was calculated for each assay plate as follows: Z’ = 1-((3SDhigh signal + 3SDlow signal)/ (high signal – low signal))^40^

A Z’ value > 0.4 was chosen as the cutoff for acceptance in the high-throughput screen.

IC50 values were calculated using the 4-parameter logistic nonlinear regression equation (log [inhibitor] vs. response):

Y=Bottom + (Top-Bottom)/(1+10^((LogIC50-X) *Hillslope))

### Cell viability Assay

A cell viability counterscreen was performed to determine whether compound-induced inhibition of reporter activity was associated with cytotoxicity. Cells were seeded in 384-well plates (Greiner Bio-One, catalog no. 781098) at 2.5 × 10³ cells per well in 50 µL of culture medium and incubated for 24 h. Compounds were then added at the concentrations used in the primary screen, followed by an additional 24 h incubation. Wells treated with 0.1% Triton X-100 for 30 min served as positive controls for cytotoxicity. CellTiter-Glo® reagent (Promega) was added at a 1:1 ratio to the culture medium (50 µL per well), and plates were shaken for 5–10 min. Luminescence was measured using a CLARIOstar® Plus plate reader (BMG Labtech, Ortenberg, Germany). Data were processed in CDD Vault (Collaborative Drug Discovery, Burlingame, CA), and luminescence readings were normalized to percentage cell viability relative to the designated controls.

### ABCA1-luciferase reporter assay

Low-passage CCF-STTG1 cells were seeded into 96-well plates at a density of 20,000 cells per well in culture medium supplemented with charcoal-stripped FBS. Cells were incubated for 24 h at 37 °C under 5% CO₂ before compound treatment. Test compounds were prepared DMSO and serially diluted tenfold across the indicated concentration range, with a final DMSO concentration not exceeding 1%. Following 24 h of compound exposure, ONE-Glo™ EX reagent (Promega) was added to each well at a volume equivalent to that of the culture medium. Plates were shaken for 3–5 min, and luminescence was measured using the ONE-Glo™ EX Luciferase Assay System on a CLARIOstar® Plus plate reader (BMG Labtech, Ortenberg, Germany). Reporter activity was normalized to the DMSO-treated control. Each concentration was tested in duplicate, and concentration–response curves were fitted by nonlinear regression using GraphPad Prism 11 to determine half-maximal effective concentrations (EC₅₀).

### Quantitative real-time PCR (qRT-PCR)

HepG2 cells were seeded into 12-well plates at 3.5x105 density per well for 24 h. Cells were treated with selected hits with and without LXR agonists for 24 hours. Following treatment, cells were lysed in 400 µL of RLT buffer. Cell lysates were immediately stored at −80 °C until RNA isolation. Total RNA was extracted using the PureLink RNA Mini Kit according to the manufacturer’s protocol. RNA concentration and purity were determined by measuring the absorbance ratio at 260 and 280 nm using a NanoDrop 2000 Spectrophotometer.

For complementary DNA (cDNA) synthesis, 1 µg of total RNA was reverse transcribed using SuperScript VILO Master Mix following the manufacturer’s instructions using the Veriti 96 Well Fast Thermal Cycler. After reverse transcription, cDNA was diluted with 60uL Rnase free water.

Quantitative real-time PCR was performed using TaqMan Universal PCR Master Mix, with 2 µL of cDNA and the corresponding gene-specific TaqMan probe in a final reaction volume of 20 µL per well using human TaqMan Gene Expression Assays (SREBF1, SCD, FASN, ACACA). Amplification and fluorescence detection were performed using QuantStudio 3. Relative gene expression was calculated using the comparative threshold cycle (2⁻ΔΔCt) method, with HPRT1 serving as the endogenous reference gene.

### Western blot analysis

Western blot analysis was performed to evaluate the effects of candidate corrector compounds on proteins involved in hepatic lipogenesis in human HepG2 cells. HepG2 cells were cultured under their respective recommended conditions and seeded into 12-well plates at 3.5x105 density per well. Following overnight attachment, cells were treated with increasing concentrations of avacopan or 17-AAG in the absence or presence of the indicated LXR agonists for 24 hours. T0901317 (0.175 µM) was used for the indicated avacopan experiments, whereas GW3965 (2 µM) was used for the corresponding 17-AAG experiments. Vehicle-treated cells served as controls.

Following treatment, cells were washed with ice-cold phosphate-buffered saline (PBS) and lysed using lysis buffer (RIPA and 2x laemeli buffer) supplemented with 1% protease and phosphatase inhibitors and 5% beta-mercaptoethanol, as appropriate. Cell lysates were collected and clarified by centrifugation. Equal amounts of protein (20 µg) were separated by SDS-PAGE and transferred onto PVDF membranes.

Membranes were blocked with blocking solution (milk powder with PBS-Tween20) for an hour at room temperature and subsequently incubated with primary antibodies against sterol regulatory element-binding protein 1 (SREBP1), fatty acid synthase (FASN), and stearoyl-CoA desaturase 1 (SCD1). Both precursor and mature forms of SREBP1 were evaluated to assess changes in SREBP1 processing. β-Actin was used as a loading control. Primary antibody incubation was performed overnight at 4° C in a shaker, followed by washing and incubation with species-specific secondary antibodies.

Immunoreactive protein bands were visualized using Super Signal West Femto Luminal/Enhancer along with Super Signal West Femto Stable/Peroxide (1:1) as detection reagents and Azure biosystems 600 for imaging system. Where applicable, band intensities were quantified by densitometric analysis using ImageJ. Protein expression was normalized to the corresponding β-actin signal and expressed relative to the appropriate vehicle- or LXR agonist-treated control. The resulting data were used to assess the effects of avacopan and 17-AAG on lipogenic protein expression.

### Coregulator recruitment TR-FRET assay

Compound EC₅₀ values were determined using an 8-point concentration-response curve. Compounds were dispensed directly from 10mM DMSO stocks into 384-well small-volume, non-binding black assay plates (Greiner 784900) using a Tecan D300 digital dispenser (Männedorf, Switzerland), with DMSO concentrations normalized across all wells. The assay was performed in buffer containing 50 mM Tris (pH 7.4), 50 mM KCl, 0.05% Triton X-100, 10% glycerol, 0.1% BSA, and 5 mM DTT, and contained 4 nM LXRα/β-GST (Thermo Fisher Scientific, PV4657/PV4660), 0.4 nM anti-GST-Terbium (Cisbio/PerkinElmer, 61GSTTLA), 9.44 nM SA-XL665 (Cisbio/PerkinElmer, 610SAXLB), and 100 nM SRC1-btn (AnaSpec, AS62152) in a final volume of 12 µL per well. Positive control wells contained 1 µM T0901317, while negative control wells contained DMSO. Plates were incubated for 1 hour at room temperature before measurements. TR-FRET measurements were acquired using a CLARIOstar Plus multimode plate reader (BMG LABTECH, Ortenberg, Germany), with excitation at 337 nm and emission measurements at 615 and 665 nm. Signals were expressed as the 665/615 nm emission ratio × 1000. Data were normalized to controls and fitted using a four-parameter Hill equation in GraphPad Prism (Boston, MA) to determine EC₅₀ values.^14^

## Author Information

### Corresponding Author

Gregory R J Thatcher - Department of Pharmacology & Toxicology, R Ken Coit College of Pharmacy, Department of Chemistry & Biochemistry, Colleges of Science and Medicine, University of Arizona, Tucson, Arizona 85721, USA;

### Author contributions

GRJT conceived the project. FA designed and coordinated the experimental approach. In vitro studies were conducted by FA, MAB, CO, KC, MR, SRM, ST, AA, SK, MS, CP and NM. Chemistry was conducted by GRV. The manuscript was written by GRJT and FA with input from all authors.

### Funding

This work was supported by U01AG076450-01. FA was funded by U01AG076450-01

#### Data Availability

All data supporting the findings of this study are publicly available with the consent of all authors.

## Abbreviations

17-AAG: 17-allylamino-17-demethoxygeldanamycin
ABCA1: ATP-binding cassette transporter A1
ABCA1-luc: ABCA1 promoter-driven luciferase reporter assay
ACC: acetyl-CoA carboxylase
ACACA: acetyl-CoA carboxylase alpha
AD: Alzheimer’s disease
ADRD: Alzheimer’s disease and related dementias
AGM: Assay Guidance Manual
AML12: alpha mouse liver 12
APOE: apolipoprotein E
APP: amyloid precursor protein
ATCC: American Type Culture Collection
Aβ: amyloid-β
C5aR1: complement component 5a receptor 1
cDNA: complementary DNA
CNS: central nervous system
CRT: coregulator recruitment TR-FRET
CSF: cerebrospinal fluid
CTG: CellTiter-Glo
CV: coefficient of variation
DMPK: drug metabolism and pharmacokinetics
DMSO: dimethyl sulfoxide
EC₅₀: half-maximal effective concentration
EC₉₀: concentration producing 90% of the maximal effect
EMEM: Eagle’s minimum essential medium
FACS: fluorescence-activated cell sorting
FAD: familial Alzheimer’s disease
FAS: fatty acid synthase
FASN: fatty acid synthase gene
FBS: fetal bovine serum
FDA: Food and Drug Administration
FXR: farnesoid X receptor
GFP: green fluorescent protein
GST: glutathione S-transferase
HDL: high-density lipoprotein
HFD: high-fat diet
HML: high-, mid-, and low-signal controls
HPRT1: hypoxanthine phosphoribosyltransferase 1
HSP90: heat shock protein 90
HTS: high-throughput screening
LBD: ligand-binding domain
LDL: low-density lipoprotein
LDL-C: low-density lipoprotein cholesterol
LXR: liver X receptor
LXRα: liver X receptor alpha
LXRβ: liver X receptor beta
LXRE: LXR response element
MK9: Merck compound 9
NCATS: National Center for Advancing Translational Sciences
NCI: National Cancer Institute
NCoR: nuclear receptor corepressor
NHR: nuclear hormone receptor
NIH: National Institutes of Health
NLAI: nonlipogenic ABCA1 inducer
NR: nuclear receptor
NR1H2: nuclear receptor subfamily 1 group H member 2
NR1H3: nuclear receptor subfamily 1 group H member 3
OCA: obeticholic acid
PAINS: pan-assay interference compounds
PBS: phosphate-buffered saline
pCRT: precision coregulator TR-FRET
PCR: polymerase chain reaction
PDAPP: platelet-derived growth factor promoter-driven amyloid precursor protein
P/S: penicillin/streptomycin
PSEN1: presenilin 1
PXR: pregnane X receptor
qPCR: quantitative polymerase chain reaction
RCT: reverse cholesterol transport
RLU: relative light units
RPMI: Roswell Park Memorial Institute
RXR: retinoid X receptor
SCAP: SREBP cleavage-activating protein
SCD: stearoyl-CoA desaturase
SCD1: stearoyl-CoA desaturase 1
SDS-PAGE: sodium dodecyl sulfate–polyacrylamide gel electrophoresis
SHP: small heterodimer partner
SMRT: silencing mediator of retinoic acid and thyroid hormone receptors
SMRT2: silencing mediator of retinoic acid and thyroid hormone receptors interaction domain 2
SRC1: steroid receptor coactivator 1
SRE: sterol regulatory element
SREBP: sterol regulatory element-binding protein
SREBP1: sterol regulatory element-binding protein 1
SREBP1c: sterol regulatory element-binding protein 1c
SREBF1: sterol regulatory element-binding transcription factor 1
SRE-luc: SRE-dependent luciferase reporter assay
SSMD: strictly standardized mean difference
T0: T0901317
T2D: type 2 diabetes
TG: triglyceride
TR-FRET: time-resolved Förster resonance energy transfer
VLDL-C).: very low-density lipoprotein cholesterol

## References

(1) Corder, E. H.; Saunders, A. M.; Strittmatter, W. J.; Schmechel, D. E.; Gaskell, P. C.; Small, G. W.; Roses, A. D.; Haines, J. L.; Pericak-Vance, M. A. Gene dose of apolipoprotein E type 4 allele and the risk of Alzheimer’s disease in late onset families. Science 1993, 261 (5123), 921–923. DOI: 10.1126/science.8346443 From NLM Medline.

(2) Sienski, G.; Narayan, P.; Bonner, J. M.; Kory, N.; Boland, S.; Arczewska, A. A.; Ralvenius, W. T.; Akay, L.; Lockshin, E.; He, L.;, et al. APOE4 disrupts intracellular lipid homeostasis in human iPSC- derived glia. Sci Transl Med 2021, 13 (583). DOI: 10.1126/scitranslmed.aaz4564 From NLM Medline.

(3) Wahrle, S. E.; Jiang, H.; Parsadanian, M.; Legleiter, J.; Han, X.; Fryer, J. D.; Kowalewski, T.; Holtzman, D. M. ABCA1 is required for normal central nervous system ApoE levels and for lipidation of astrocyte-secreted apoE. J Biol Chem 2004, 279 (39), 40987–40993. DOI: 10.1074/jbc.M407963200 From NLM Medline.

(4) Wahrle, S. E.; Jiang, H.; Parsadanian, M.; Kim, J.; Li, A.; Knoten, A.; Jain, S.; Hirsch-Reinshagen, V.; Wellington, C. L.; Bales, K. R.;, et al. Overexpression of ABCA1 reduces amyloid deposition in the PDAPP mouse model of Alzheimer disease. J Clin Invest 2008, 118 (2), 671–682. DOI: 10.1172/JCI33622 From NLM Medline.

(5) Repa, J. J.; Turley, S. D.; Lobaccaro, J. A.; Medina, J.; Li, L.; Lustig, K.; Shan, B.; Heyman, R. A.; Dietschy, J. M.; Mangelsdorf, D. J. Regulation of absorption and ABC1-mediated efflux of cholesterol by RXR heterodimers. Science 2000, 289 (5484), 1524–1529. DOI: 10.1126/science.289.5484.1524 From NLM Medline.

(6) Venkateswaran, A.; Laffitte, B. A.; Joseph, S. B.; Mak, P. A.; Wilpitz, D. C.; Edwards, P. A.; Tontonoz, P. Control of cellular cholesterol efflux by the nuclear oxysterol receptor LXRα. Proceedings of the National Academy of Sciences 2000, 97 (22), 12097–12102. DOI: doi:10.1073/pnas.200367697.

(7) Repa, J. J.; Liang, G.; Ou, J.; Bashmakov, Y.; Lobaccaro, J. M.; Shimomura, I.; Shan, B.; Brown, M. S.; Goldstein, J. L.; Mangelsdorf, D. J. Regulation of mouse sterol regulatory element-binding protein- 1c gene (SREBP-1c) by oxysterol receptors, LXRalpha and LXRbeta. Genes Dev 2000, 14 (22), 2819– 2830. DOI: 10.1101/gad.844900 From NLM Medline.

(8) Schultz, J. R.; Tu, H.; Luk, A.; Repa, J. J.; Medina, J. C.; Li, L.; Schwendner, S.; Wang, S.; Thoolen, M.; Mangelsdorf, D. J.;, et al. Role of LXRs in control of lipogenesis. Genes Dev 2000, 14 (22), 2831– 2838. DOI: 10.1101/gad.850400 From NLM Medline.

(9) Wagner, B. L.; Valledor, A. F.; Shao, G.; Daige, C. L.; Bischoff, E. D.; Petrowski, M.; Jepsen, K.; Baek, S. H.; Heyman, R. A.; Rosenfeld, M. G.;, et al. Promoter-specific roles for liver X receptor/corepressor complexes in the regulation of ABCA1 and SREBP1 gene expression. Mol Cell Biol 2003, 23 (16), 5780–5789. DOI: 10.1128/MCB.23.16.5780-5789.2003 From NLM Medline.

(10) Joseph, S. B.; McKilligin, E.; Pei, L.; Watson, M. A.; Collins, A. R.; Laffitte, B. A.; Chen, M.; Noh, G.; Goodman, J.; Hagger, G. N.;, et al. Synthetic LXR ligand inhibits the development of atherosclerosis in mice. Proc Natl Acad Sci U S A 2002, 99 (11), 7604–7609. DOI: 10.1073/pnas.112059299 From NLM Medline.

(11) Kick, E. K.; Busch, B. B.; Martin, R.; Stevens, W. C.; Bollu, V.; Xie, Y.; Boren, B. C.; Nyman, M. C.; Nanao, M. H.; Nguyen, L.;, et al. Discovery of Highly Potent Liver X Receptor beta Agonists. ACS Med Chem Lett 2016, 7 (12), 1207–1212. DOI: 10.1021/acsmedchemlett.6b00234 From NLM PubMed- not-MEDLINE.

(12) Kirchgessner, T. G.; Sleph, P.; Ostrowski, J.; Lupisella, J.; Ryan, C. S.; Liu, X.; Fernando, G.; Grimm, D.; Shipkova, P.; Zhang, R.;, et al. Beneficial and Adverse Effects of an LXR Agonist on Human Lipid and Lipoprotein Metabolism and Circulating Neutrophils. Cell Metab 2016, 24 (2), 223–233. DOI: 10.1016/j.cmet.2016.07.016 From NLM Medline.

(13) Velma, G. R.; Laham, M. S.; Lewandowski, C.; Valencia-Olvera, A. C.; Balu, D.; Moore, A.; Ackerman-Berrier, M.; Rychetsky, P.; Penton, C.; Musku, S. R.;, et al. Nonlipogenic ABCA1 Inducers (NLAI) for Alzheimer’s Disease Validated in a Mouse Model Expressing Human APOE3/APOE4. J Med Chem 2024, 67 (17), 15061–15079. DOI: 10.1021/acs.jmedchem.4c00733 From NLM Medline.

(14) Laham, M. S.; Ackerman-Berrier, M. S.; Alam, F.; Turner, S.; Velma, G. R.; Penton, C.; Musku, S. R.; Rana, M.; Thulasingam, S.; Annadurai, A.;, et al. Exploration of precision coregulator TR-FRET identifies diverse signatures for LXR ligands relevant to discovery of nonlipogenic ABCA1 inducers. Elife 2026, 14. DOI: 10.7554/eLife.109146 From NLM Medline.

(15) Belorusova, A. Y.; Evertsson, E.; Hovdal, D.; Sandmark, J.; Bratt, E.; Maxvall, I.; Schulman, I. G.; Akerblad, P.; Lindstedt, E. L. Structural analysis identifies an escape route from the adverse lipogenic effects of liver X receptor ligands. Commun Biol 2019, 2, 431. DOI: 10.1038/s42003-019-0675-0 From NLM Medline.

(16) Griffett, K.; Solt, L. A.; El-Gendy Bel, D.; Kamenecka, T. M.; Burris, T. P. A liver-selective LXR inverse agonist that suppresses hepatic steatosis. ACS Chem Biol 2013, 8 (3), 559–567. DOI: 10.1021/cb300541g From NLM Medline.

(17) Watanabe, M.; Houten, S. M.; Wang, L.; Moschetta, A.; Mangelsdorf, D. J.; Heyman, R. A.; Moore, D. D.; Auwerx, J. Bile acids lower triglyceride levels via a pathway involving FXR, SHP, and SREBP- 1c. J Clin Invest 2004, 113 (10), 1408–1418. DOI: 10.1172/JCI21025 From NLM Medline.

(18) Toporova, L.; Grimaldi, M.; Boulahtouf, A.; Balaguer, P. Assessing the Selectivity of FXR, LXRs, CAR, and RORgamma Pharmaceutical Ligands With Reporter Cell Lines. Front Pharmacol 2020, 11, 1122. DOI: 10.3389/fphar.2020.01122 From NLM PubMed-not-MEDLINE.

(19) Houck, K. A.; Borchert, K. M.; Hepler, C. D.; Thomas, J. S.; Bramlett, K. S.; Michael, L. F.; Burris, T. P. T0901317 is a dual LXR/FXR agonist. Mol Genet Metab 2004, 83 (1-2), 184–187. DOI: 10.1016/j.ymgme.2004.07.007 From NLM Medline.

(20) Mitro, N.; Vargas, L.; Romeo, R.; Koder, A.; Saez, E. T0901317 is a potent PXR ligand: implications for the biology ascribed to LXR. FEBS Lett 2007, 581 (9), 1721–1726. DOI: 10.1016/j.febslet.2007.03.047 From NLM Medline.

(21) Collins, J. L.; Fivush, A. M.; Watson, M. A.; Galardi, C. M.; Lewis, M. C.; Moore, L. B.; Parks, D. J.; Wilson, J. G.; Tippin, T. K.; Binz, J. G.;, et al. Identification of a nonsteroidal liver X receptor agonist through parallel array synthesis of tertiary amines. J Med Chem 2002, 45 (10), 1963–1966. DOI: 10.1021/jm0255116 From NLM Medline.

(22) Chisholm, J. W.; Hong, J.; Mills, S. A.; Lawn, R. M. The LXR ligand T0901317 induces severe lipogenesis in the db/db diabetic mouse. J Lipid Res 2003, 44 (11), 2039–2048. DOI: 10.1194/jlr.M300135-JLR200 From NLM Medline.

(23) Koldamova, R. P.; Lefterov, I. M.; Staufenbiel, M.; Wolfe, D.; Huang, S.; Glorioso, J. C.; Walter, M.; Roth, M. G.; Lazo, J. S. The liver X receptor ligand T0901317 decreases amyloid beta production in vitro and in a mouse model of Alzheimer’s disease. J Biol Chem 2005, 280 (6), 4079–4088. DOI: 10.1074/jbc.M411420200 From NLM Medline.

(24) Baranowski, M.; Zabielski, P.; Blachnio-Zabielska, A. U.; Harasim, E.; Chabowski, A.; Gorski, J. Insulin-sensitizing effect of LXR agonist T0901317 in high-fat fed rats is associated with restored muscle GLUT4 expression and insulin-stimulated AS160 phosphorylation. Cell Physiol Biochem 2014, 33 (4), 1047–1057. DOI: 10.1159/000358675 From NLM Medline.

(25) Cui, W.; Sun, Y.; Wang, Z.; Xu, C.; Xu, L.; Wang, F.; Chen, Z.; Peng, Y.; Li, R. Activation of liver X receptor decreases BACE1 expression and activity by reducing membrane cholesterol levels. Neurochem Res 2011, 36 (10), 1910–1921. DOI: 10.1007/s11064-011-0513-3 From NLM Medline.

(26) Collins, J. L.; Fivush, A. M.; Watson, M. A.; Galardi, C. M.; Lewis, M. C.; Moore, L. B.; Parks, D. J.; Wilson, J. G.; Tippin, T. K.; Binz, J. G.; et al. Receptor agonist through parallel array synthesis of Tertiary Amines.

(27) Miao, B.; Zondlo, S.; Gibbs, S.; Cromley, D.; Hosagrahara, V. P.; Kirchgessner, T. G.; Billheimer, J.; Mukherjee, R. Raising HDL cholesterol without inducing hepatic steatosis and hypertriglyceridemia by a selective LXR modulator. J Lipid Res 2004, 45 (8), 1410–1417. DOI: 10.1194/jlr.M300450-JLR200 From NLM Medline.

(28) Litvinchuk, A.; Suh, J. H.; Guo, J. L.; Lin, K.; Davis, S. S.; Bien-Ly, N.; Tycksen, E.; Tabor, G. T.; Remolina Serrano, J.; Manis, M.;, et al. Amelioration of Tau and ApoE4-linked glial lipid accumulation and neurodegeneration with an LXR agonist. Neuron 2024, 112 (3), 384–403.e388. DOI: 10.1016/j.neuron.2023.10.023 (accessed 2026/11/18).

(29) Katz, A.; Udata, C.; Ott, E.; Hickey, L.; Burczynski, M. E.; Burghart, P.; Vesterqvist, O.; Meng, X. Safety, pharmacokinetics, and pharmacodynamics of single doses of LXR-623, a novel liver X-receptor agonist, in healthy participants. J Clin Pharmacol 2009, 49 (6), 643–649. DOI: 10.1177/0091270009335768 From NLM Medline.

(30) Stachel, S. J.; Zerbinatti, C.; Rudd, M. T.; Cosden, M.; Suon, S.; Nanda, K. K.; Wessner, K.; DiMuzio, J.; Maxwell, J.; Wu, Z.;, et al. Identification and in Vivo Evaluation of Liver X Receptor beta- Selective Agonists for the Potential Treatment of Alzheimer’s Disease. J Med Chem 2016, 59 (7), 3489– 3498. DOI: 10.1021/acs.jmedchem.6b00176 From NLM Medline.

(31) van der Hoorn, J.; Lindén, D.; Lindahl, U.; Bekkers, M.; Voskuilen, M.; Nilsson, R.; Oscarsson, J.; Lindstedt, E.; Princen, H. Low dose of the liver X receptor agonist, AZ876, reduces atherosclerosis in APOE*3Leiden mice without affecting liver or plasma triglyceride levels. Br J Pharmacol 2011, 162 (7), 1553–1563. DOI: 10.1111/j.1476-5381.2010.01168.x From NLM.

(32) Cannon, M. V.; Yu, H.; Candido, W. M.; Dokter, M. M.; Lindstedt, E. L.; Sillje, H. H.; van Gilst, W. H.; de Boer, R. A. The liver X receptor agonist AZ876 protects against pathological cardiac hypertrophy and fibrosis without lipogenic side effects. Eur J Heart Fail 2015, 17 (3), 273–282. DOI: 10.1002/ejhf.243 From NLM Medline.

(33) Ben Aissa, M.; Lewandowski, C. T.; Ratia, K. M.; Lee, S. H.; Layden, B. T.; LaDu, M. J.; Thatcher, G. R. J. Discovery of Nonlipogenic ABCA1 Inducing Compounds with Potential in Alzheimer’s Disease and Type 2 Diabetes. ACS Pharmacol Transl Sci 2021, 4 (1), 143–154. DOI: 10.1021/acsptsci.0c00149 From NLM PubMed-not-MEDLINE.

(34) Lewandowski, C. T.; Khan, M. W.; BenAissa, M.; Dubrovskyi, O.; Ackerman-Berrier, M.; LaDu, M. J.; Layden, B. T.; Thatcher, G. R. J. Metabolomic analysis of a selective ABCA1 inducer in obesogenic challenge provides a rationale for therapeutic development. EBioMedicine 2021, 66, 103287. DOI: 10.1016/j.ebiom.2021.103287 From NLM Medline.

(35) Brown, M. S.; Goldstein, J. L. The SREBP pathway: regulation of cholesterol metabolism by proteolysis of a membrane-bound transcription factor. Cell 1997, 89 (3), 331–340. DOI: 10.1016/s0092-8674(00)80213-5 From NLM Medline.

(36) Kalaany, N. Y.; Mangelsdorf, D. J. LXRS and FXR: the yin and yang of cholesterol and fat metabolism. Annu Rev Physiol 2006, 68, 159–191. DOI: 10.1146/annurev.physiol.68.033104.152158 From NLM Medline.

(37) Beaven, S. W.; Tontonoz, P. Nuclear receptors in lipid metabolism: targeting the heart of dyslipidemia. Annu Rev Med 2006, 57, 313–329. DOI: 10.1146/annurev.med.57.121304.131428 From NLM Medline.

(38) Miyazaki, T. H. A.; Ikegami, T.; Iida, T.; Matsuzaki, Y. Human-specific dual regulations of FXR- activation for reduction of fatty liver using in vitro cell culture model.

(39) Sarine Markossian, E.-i.-C., Abigail Grossman, Managing Editor, and Hannah Baskir, Scientific Program Manager. Associate Editors: Michelle Arkin, Douglas Auld, Christopher Austin, Jonathan Baell, Kyle Brimacombe, Thomas D.Y. Chung, Nathan P. Coussens, Jayme L. Dahlin, Viswanath Devanarayan, Timothy L. Foley, Marcie Glicksman, Kirill Gorshkov, Stefan Grotegut, Matthew D. Hall, Samuel Hoare, James Inglese, Philip W. Iversen, Madhu Lal-Nag, Zhuyin Li, Jason R. Manro, James McGee, Allison Norvil, Mackenzie Pearson, Terry Riss, Peter Saradjian, G. Sitta Sittampalam, Michael A. Tarselli, O. Joseph Trask, Jr., Jeffrey R. Weidner, Mary Jo Wildey, Kelli Wilson, Menghang Xia, and Xin Xu. Assay Guidance Manual. Bethesda (MD). 2004.

(40) J, Z. A simple statistics parameter for use in evaluation and validation of high throughput screening assays. SLAS Discovery.

(41) Zhang, X. D. A pair of new statistical parameters for quality control in RNA interference high- throughput screening assays.

(42) Kuan, Y. C.; Hashidume, T.; Shibata, T.; Uchida, K.; Shimizu, M.; Inoue, J.; Sato, R. Heat Shock Protein 90 Modulates Lipid Homeostasis by Regulating the Stability and Function of Sterol Regulatory Element-binding Protein (SREBP) and SREBP Cleavage-activating Protein. J Biol Chem 2017, 292 (7), 3016–3028. DOI: 10.1074/jbc.M116.767277 From NLM Medline.

