## Supplemental Information for "Nonlipogenic ABCA1 inducers (NLAI): screening for correctors of unwanted lipogenesis"

*Correspondence: grjthatcher@arizona.edu


**Supplementary Information**

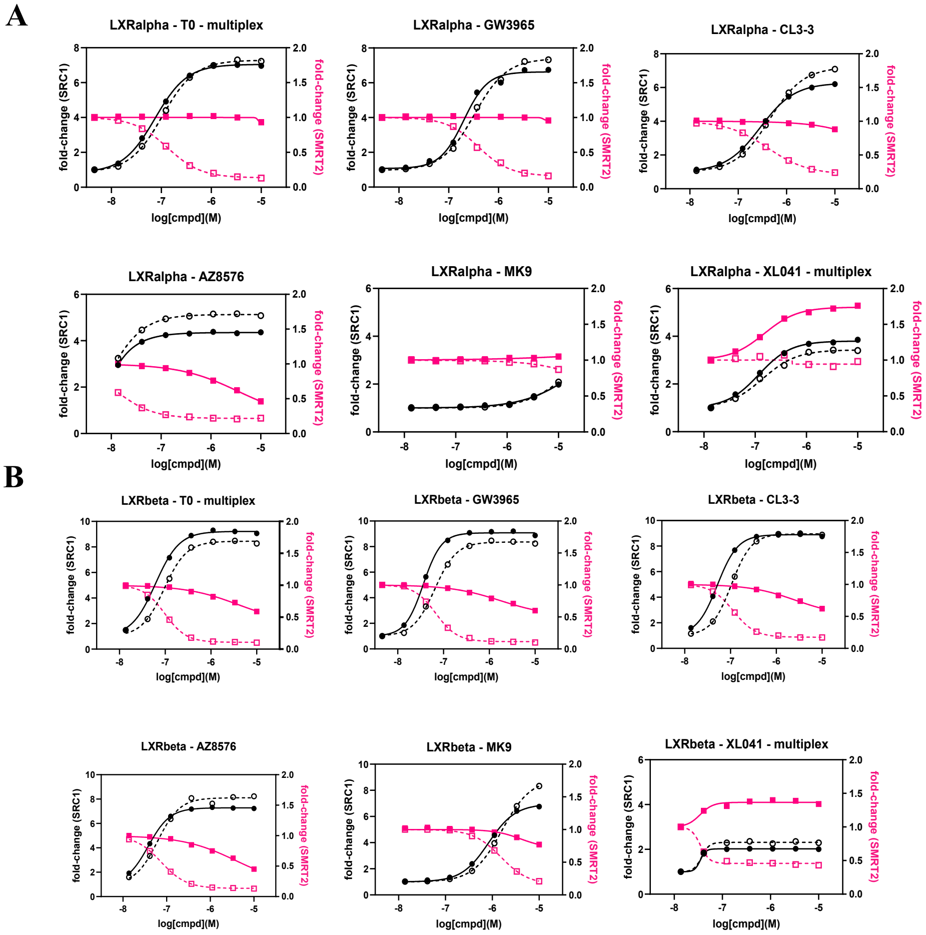


**Figure-S1:** LXR activation mediates beneficial effects and unwanted lipogenesis in liver. A, and B. representing the coregulator recruitment assay for all the LXR agonists in both LXRalpha and LXRbeta respectively.

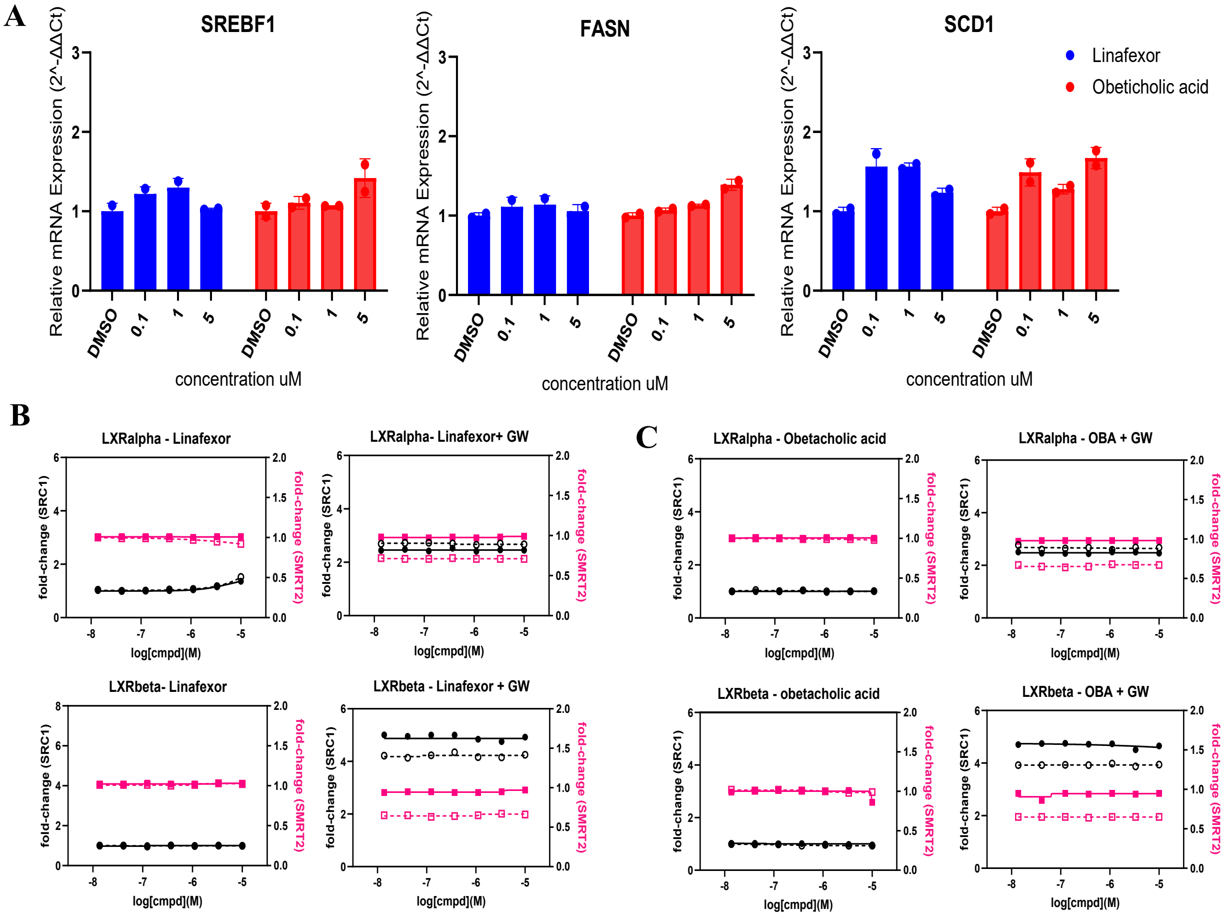


**Figure-S2:** A. Representing 3 points dose response for mRNA expression of different lipogenic genes for Linafexor (Blue)and Obeticholic acid (RED) in HepG2 cells. B, and C. Representing the coregulator recruitment of Linafexor and Obeticholic acid with and without GW3965 (LXRalpha- 1.4 uM, LXRbeta- 0.382 uM) respectively.

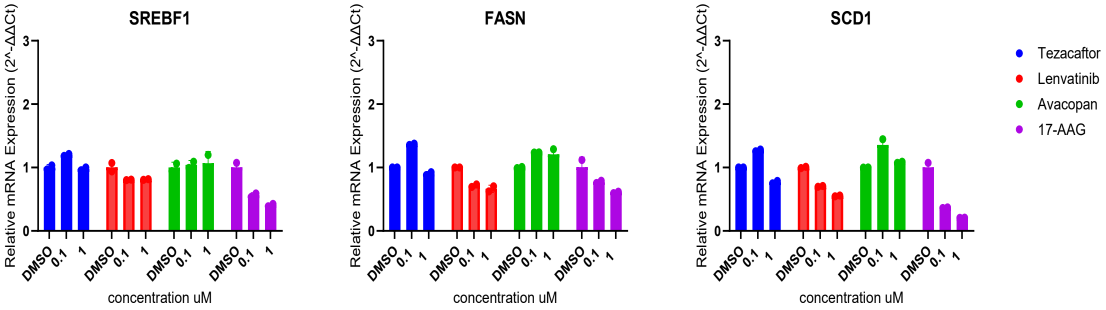


**Figure-S3:** 3 points dose response of Tezacaftor (Blue), Lenvatinib (Red), Avacopan (Green), and 17-AAG (Purple) representing the mRBA expression of SREBF1, FASN, and SCD1 genes in HepG2 cells.

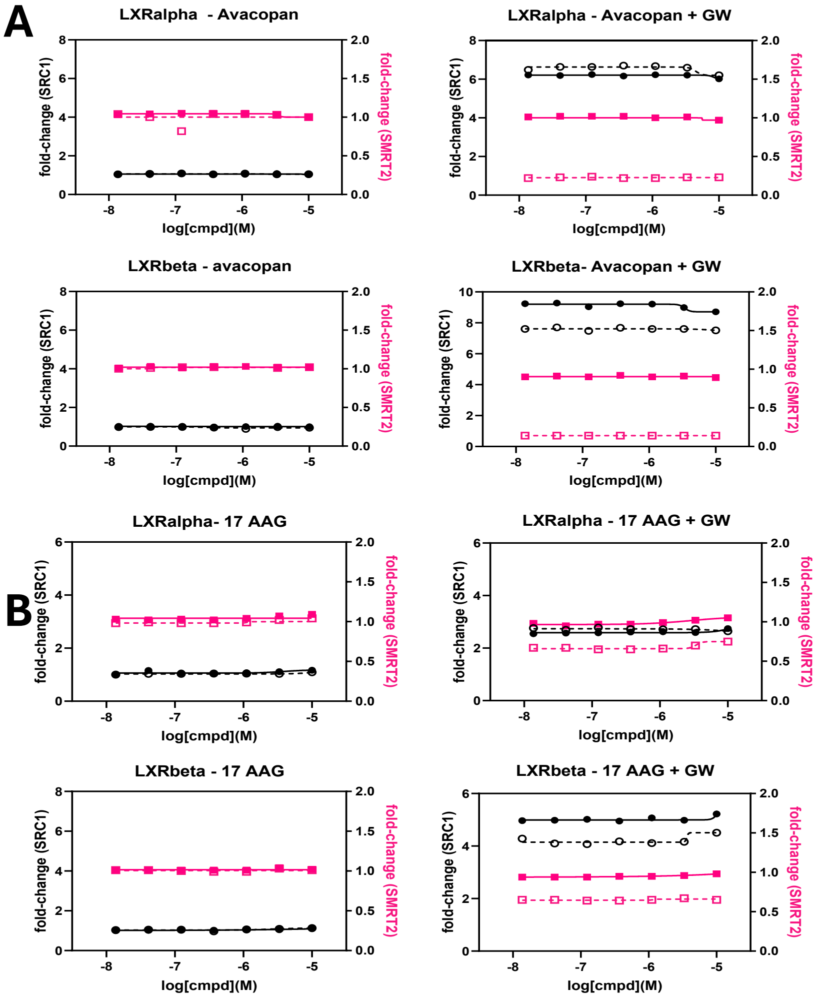



**Figure-S4:** A, and B. representing the dose response of Avacopan and 17-AAG respectively for the coregulator recruitment with and without GW3965 for both LXRalpha and LXRbeta (LXRalpha- 1.4 uM, LXRbeta- 0.382 uM)

| | Relative Density | | | | |
|---|---|---|---|---|---|
| | ***FASN*** | ***SREBP1 (precursor)*** | ***SREBP1 (mature)*** | ***SCD1*** | ***Actin*** |
| **DMSO** | 0.665 | 0.167 | 0.875 | 0.446 | 1.00 |
| **Avacopan 0.1uM** | 0.306 | 0.279 | 0.896 | 0.402 | 1.00 |
| **Avacopan 1uM** | 0.444 | 0.101 | 1.084 | 0.396 | 1.00 |
| **Avacopan 5uM** | 0.241 | 0.923 | 1.038 | 0.193 | 1.00 |
| **Avacopan 10uM** | 0.503 | 0.451 | 0.785 | 0.155 | 1.00 |
| **Avacopan 0.1uM + T0** | 0.595 | 1.023 | 1.301 | 0.637 | 1.00 |
| **Avacopan 1uM + T0** | 0.203 | 0.953 | 1.376 | 0.617 | 1.00 |
| **Avacopan 5uM + T0** | 0.185 | 1.061 | 1.440 | 0.478 | 1.00 |
| **Avacopan 10uM + T0** | 0.332 | 1.227 | 1.834 | 0.454 | 1.00 |
| **SR9238** | 0.670 | 0.214 | 0.951 | 0.266 | 1.00 |
| **SR9238 + T0** | 0.962 | 1.190 | 0.939 | 0.644 | 1.00 |
| **T0901317 (0.175uM)** | 0.972 | 0.490 | 1.267 | 0.696 | 1.00 |

| | Relative Density | | | | |
|---|---|---|---|---|---|
| | ***FASN*** | ***SREBP1 (precursor)*** | ***SREBP1 (matured)*** | ***SCD1*** | ***Actin*** |
| **DMSO** | 0.389 | 0.163 | 1.499 | 1.091 | 1.00 |
| **GW3965 (2uM)** | 0.836 | 0.942 | 2.636 | 1.228 | 1.00 |
| **17-AAG 0.1uM** | 0.263 | 0.215 | 1.529 | 0.870 | 1.00 |
| **17-AAG 1uM** | 0.196 | 0.079 | 1.042 | 0.594 | 1.00 |
| **17-AAG 5uM** | 0.622 | 0.000 | 0.668 | 0.484 | 1.00 |
| **17-AAG 0.1uM + GW** | 0.627 | 0.282 | 1.715 | 0.810 | 1.00 |
| **17-AAG 1uM + GW** | 0.291 | 0.345 | 1.584 | 0.686 | 1.00 |
| **17-AAG 5uM + GW** | 0.349 | 0.309 | 1.502 | 0.572 | 1.00 |

**Table-S1:** ImageJ-based densitometric quantification of Western blot protein bands following Avacopan and 17-AAG treatment in HepG2 cells.
